# A spatial division of labour in the human spliceosome protects the 3′ splice site

**DOI:** 10.64898/2026.12.13.773744

**Authors:** Hu Cang, Sha Sun

## Abstract

In human RNA splicing, intron ends are marked by just two nucleotides, AG, yet over half of expressed 3′ splice sites have another AG within 12 nucleotides whose use alters the mRNA. How the spliceosome achieves single-site precision from so minimal a signal remains elusive. Mapping splicing errors after loss of single proteins onto atomic structures uncovers a spatial division of labour. Distinct proteins protect successive exon segments: three act mainly at 3 nt, NKAP at 6–12 nt, the helicase DHX8 mainly from 13 nt, and SLU7 at every distance. The NKAP–DHX8 boundary lies near the exit of a PRPF8 channel holding 12–15 nucleotides, beyond which DHX8 maintains preference for strong AGs. Held-out data confirm the position, targets and AG preference of DHX8. Corresponding errors occur in human cancers, a zebrafish intellectual-disability model and a plant mutant, supporting geometric confinement near the active site and proofreading beyond it.

## Introduction

The end of an intron, the 3′ splice site, is marked by only two nucleotides, AG. The dinucleotide occurs by chance about once in every 16 positions, so competing AGs commonly follow within the first nucleotides of the exon. As a rule the spliceosome uses the first AG after the branch point, the intron adenosine that reacts in the first step of splicing. A stronger AG a short distance downstream can still compete with it^1,2^. Use of a competing AG removes a few nucleotides from the mRNA, which deletes amino acids or shifts the reading frame^3,4^.

Selection of the first AG is not automatic. When certain spliceosome proteins are lost, competing AGs are used several-fold more often. The spliceosome must therefore exclude these AGs from its catalytic centre, but how it does so is unclear. Consider three exons in which a competing AG lies 3, 9 or 15 nucleotides (nt) after the normal one. Does the same part of the spliceosome exclude all three?

Splicing proceeds in two steps, and the 3′ splice site is used in the second, exon ligation. Structures of the human spliceosome before and after this step have defined the proteins that surround the 3′ splice site. Seven have no counterpart in budding yeast: FAM32A, SDE2, PRKRIP1, NKAP, FAM50A, C9orf78 and CACTIN^5–8^. Together with the conserved SLU7, CDC40, PRPF18 and the helicase DHX8, we call them second-step factors. In one of these structures the RNA beyond the 3′ splice site runs through a channel of PRPF8 for about 14 nucleotides and then on to DHX8^8^.

Loss of such proteins makes splicing less accurate. Without SLU7, incorrect AGs are activated^9^. In HeLa cells, knockdown of FAM32A, SDE2, PRKRIP1, NKAP or FAM50A favours the downstream one of two AGs 3 nt apart^8^. For this distance the mechanism is becoming clear, as FAM32A, SDE2 and PRPF18 stabilise the upstream site in the catalytic centre^10^. Tumours with variants in *NKAP*, *PRPF8*, *FAM50A* or *SLU7* share a pan-cancer signature, in which 87% of the upregulated alternative 3′ splice sites lie 5–12 nt downstream of the normal one^11^. These studies suggest that distance matters, but not whether each protein guards a range of its own.

On the intron side, distance is known to matter. In yeast extracts, Slu7 and Prp18 are needed when the branch point lies 12 nt or more from the 3′ splice site. Prp22, the counterpart of DHX8, is needed when it lies 21 nt or more away^12–16^. In *C. elegans*, weak alleles of the homologues of DHX8 and DDX41 favour the upstream one of two sites that are almost all within 18 nt of each other. A proofreading step that senses the distance from the branch point was proposed^17^.

On the exon side, knockdown of SLU7 in human cells altered the use of a site 12 nt away but not of one 3 nt away^18^. Over which distances each protein protects the normal site in human cells, and from which point these distances are measured, has not been determined.

A physical consideration suggests why distance along the exon should matter. At exon ligation the normal AG is docked, that is, bound in the catalytic centre. A competing AG can be used if the RNA advances until this AG takes the place of the normal one. AGs at 3, 9 and 15 nt lie in different protein surroundings, so different proteins may oppose this movement.

To test this, we started from every expressed 3′ splice site, the normal site, and catalogued all other AGs nearby, used or not, as competing AGs. We then estimated how loss of a factor changes the odds of splicing to each of them. The G of an AG at distance k is nucleotide +k of the exon, so functional ranges can be placed on published structures. We applied this measure to 40 perturbations of splicing factors in cultured cells and to mutants of zebrafish, mouse, *C. elegans* and *Arabidopsis*. We also examined tumours with variants or silencing of these factors and nearly a thousand cancer cell lines (Supplementary Table 1; Supplementary Data 1).

Here we show that fidelity at the human 3′ splice site is partitioned by distance. PRKRIP1, C9orf78 and SDE2 act mainly against AGs 3 nt away and FAM32A against those from 3 to 12 nt. NKAP acts at 6–12 nt, DHX8 mainly from 13 nt and SLU7 at every distance. The NKAP and DHX8 ranges meet near 12 nt, and the DHX8 boundary is measured from the normal AG, not from the branch point. Estimated from sequencing data alone, it lies near the exit of the PRPF8 channel. A data set held out for testing confirmed the position, target sites and AG preference of DHX8.

These results support a geometric model of 3′ splice site fidelity. Once the normal AG is docked, the exon that follows is shielded in successive segments, each by a different part of the spliceosome.

## Results

### Second-step factors divide the 3′ exon into three ranges

Competing AGs are common but almost silent. In HeLa cells, 54% of 72,049 expressed 3′ splice sites are followed by another AG within 12 nt. At 47% of the sites one lies at 6–12 nt, yet these AGs receive only 0.035% of the reads, and 0.041–0.047% in three other cell lines. AGs at 3 nt receive 2%. Coding exons contain fewer AGs at 3 nt than expected (0.59 times) but do not avoid those at 6–12 nt (1.02 times, 1.01–1.04). Nor do such AGs impede removal of the intron, as its retention is 0.95 to 1.01 times that at matched sites without one (Supplementary Data 2).

To measure how this exclusion depends on distance, we counted the reads at every competing AG, including those with none (Fig. 1a). The change in use of an AG after loss of a factor, relative to the normal site, is given as a natural log odds ratio. Here 0 means no change, 0.7 a doubling and 2.3 a tenfold rise of the odds. Positive values mean increased use of the competing AG, which we call activation.

**Fig. 1.**
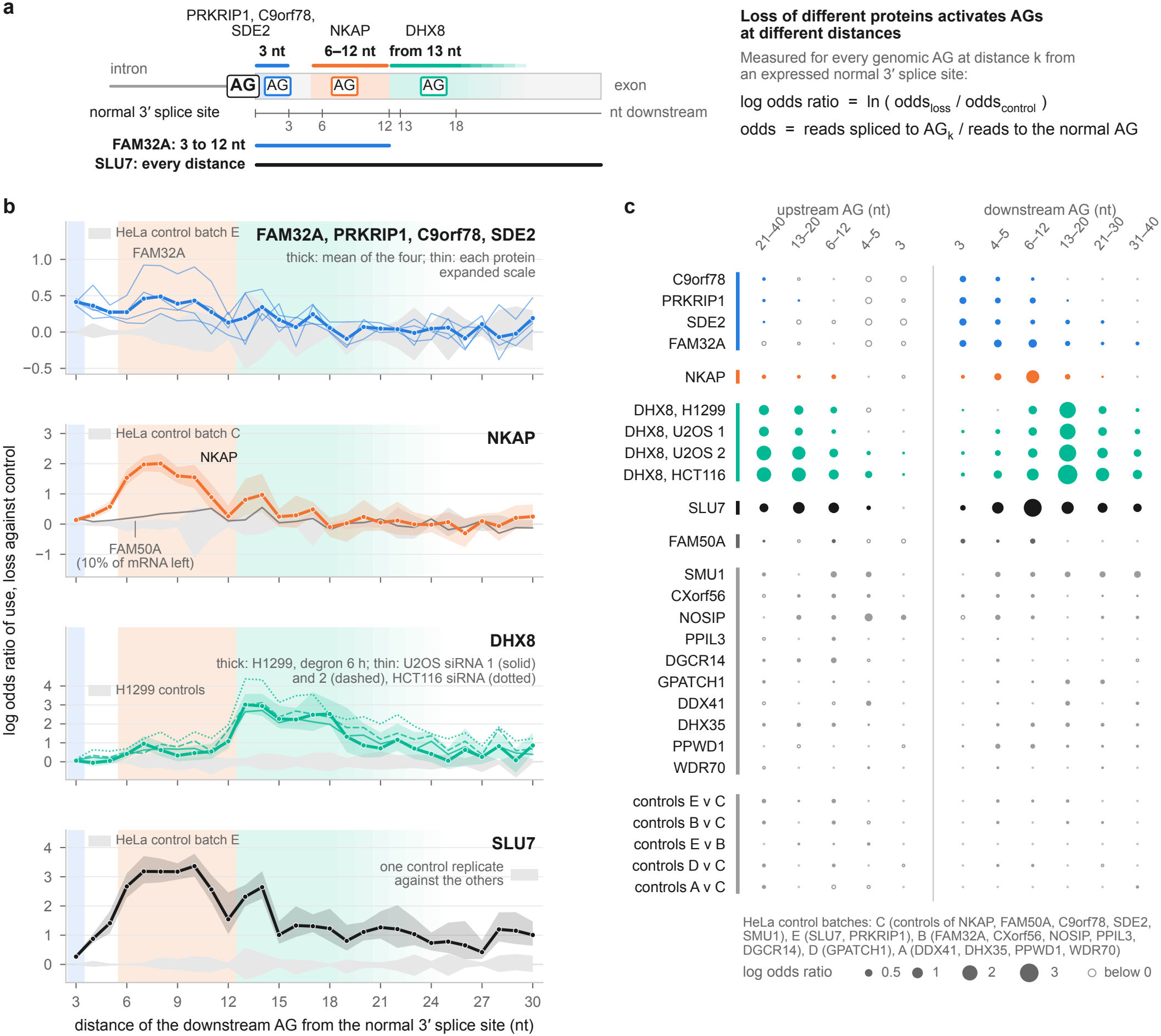
Loss of different second-step factors activates AGs at different distances from the 3′ splice site. **a**, The measure: natural logarithm of the change in the odds of splicing to a competing AG at distance k, relative to the normal AG, after loss of a factor (log odds ratio). The normal AG is the one most used in controls; a competing AG is any other genomic AG, used or not. Its G lies at exon position +k. Coloured bars, and tints in b, mark the distances at which loss of each protein differs most from the others: 3 nt (blue; PRKRIP1, C9orf78 and SDE2), 6–12 nt (orange; NKAP) and from 13 nt (aqua; DHX8). Lines below, FAM32A (3 to 12 nt) and SLU7 (every distance). **b**, Log odds ratio at each distance for AGs preceded by C or T, the usual context of a 3′ splice site. Top, knockdown of FAM32A, PRKRIP1, C9orf78 and SDE2 in HeLa (thin) and their mean (thick), on an expanded scale. Second row, NKAP (orange) and FAM50A (grey; 10% of its mRNA remained). Third row, DHX8 loss by degron in H1299 at 6 h (thick), by two siRNAs in U2OS (thin, solid and dashed) and by one in HCT116 (thin, dotted). Bottom, SLU7 in HeLa (black). Bands around the thick lines, 95% intervals from 2,000 gene resamples (none for the mean in the top row, for FAM50A or for thin lines); grey bands, range of single control replicates against the other controls (top and bottom, HeLa batch E; second row, batch C; third row, H1299). **c**, The same values by zone of distance, upstream and downstream of the normal site. Dot area is proportional to the log odds ratio; open circles, values below zero; small pale dots, absolute values below 0.05; blank, no estimate. Colours as in a; grey, FAM50A, the ten other proteins of the series and comparisons between HeLa control batches. Three replicates per HeLa knockdown and control batch; four libraries per condition for DHX8.

Different second-step factors protect different stretches of the exon (Fig. 1b,c). We compared four zones of distance, 3, 4–5, 6–12 and 13–20 nt. In HeLa cells, knockdown of FAM32A, PRKRIP1, C9orf78 or SDE2 activates AGs at 3 nt. We refer to these four as the 3-nt factors. Their log odds ratios at 3 nt are 0.36–0.46, about 1.4- to 1.6-fold higher odds, in line with earlier reports of a preference for this distance^8,19^. Comparisons of HeLa controls with one another stay within ±0.13 in these zones.

One of the four, FAM32A, acts over a wider range and reaches 0.62 at 6–12 nt. NKAP knockdown has little effect at 3 nt (0.14), peaks at 6–12 nt (1.48) and falls to 0.26 at 13–20 nt, with a smaller rise at 13 and 14 nt. SLU7 knockdown activates AGs at every distance downstream and at most distances upstream (Fig. 1c).

Counting every AG changes the picture given by lists of significant events. In the published list for the HeLa series, NKAP appears mainly as a factor for sites 3 nt apart, with 24 events at 3 nt and 12 at 6–12 nt^8^. Such lists depend on which AGs are already in use. Over all AGs its effect is largest at 6–12 nt.

### Protection at 3 nt and 6–12 nt is separable

If the factors differed only in strength, the stronger knockdown would have the larger effect at every distance. We found instead that NKAP and FAM32A change order between 3 nt and 6–12 nt, so that their profiles cross (Fig. 2a,b). With common baseline-use strata and weights (Methods), the effect of FAM32A knockdown exceeds that of NKAP at 3 nt by 0.34 (95% interval 0.21–0.46), about 1.4-fold higher odds. NKAP exceeds FAM32A at 6–12 nt by 0.56 (0.42–0.69). The crossing repeats for PRKRIP1 and in the remaining reads of each run, which were not used in the first analysis (Fig. 2b, open symbols).

**Fig. 2.**
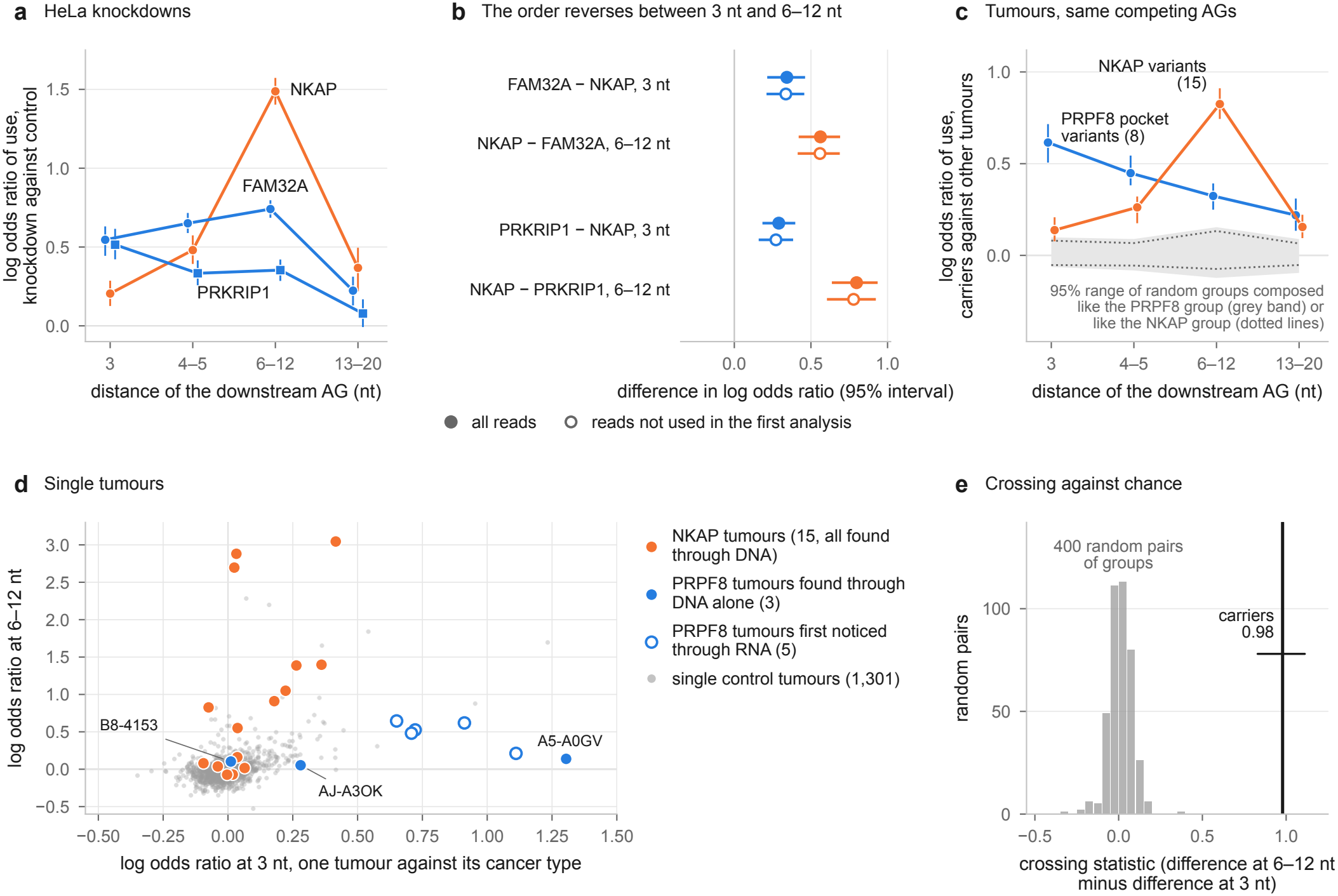
The NKAP profile crosses those of FAM32A and PRKRIP1 in cells, and that of *PRPF8* variants in tumours. **a**, Log odds ratio by zone in HeLa knockdowns of NKAP (orange), FAM32A (blue circles) and PRKRIP1 (blue squares); three replicates each. **b**, Differences between knockdowns with common baseline-use strata and weights; blue, at 3 nt, orange, at 6–12 nt. Filled symbols, all reads; open symbols, reads not used in the first analysis. **c**, Tumours with *NKAP* variants (n = 15, orange) and with *PRPF8* variants at three positions of the pocket near the 3′ splice site (pocket variants; n = 8, blue), against other tumours of the same cancer type. Grey band, 95% range of 400 random groups with the composition of the PRPF8 group; dotted lines, the same for the NKAP group. **d**, Single tumours at 3 nt and at 6–12 nt, each against its cancer type. Orange, NKAP tumours, all found through DNA; filled blue, the three PRPF8 tumours found through DNA alone, with their TCGA codes; open blue, the five first noticed through RNA; grey, 1,301 single control tumours. Values in a to c are computed within groups of AGs of similar use in controls (stratified; Methods) and differ slightly from those in Fig. 1; values in d are computed without strata. **e**, Difference between the two groups at 6–12 nt minus that at 3 nt. Vertical line, observed value for the variant carriers (0.98); horizontal bar, its 95% interval (0.83 to 1.11); histogram, 400 random pairs of groups. Bars in a to c, 95% intervals from gene resampling.

SLU7 acts at every distance, and the same comparison shows it. With common baseline-use strata and weights, it matches FAM32A and PRKRIP1 at 3 nt (differences within 0.04) and exceeds both at 6–12 nt (by 1.13 and 1.36; Supplementary Data 2).

Tumours with variants in *NKAP* or *PRPF8* were reported to share one signature^11^. The same crossing separates them (Fig. 2c). One group has 15 tumours with a variant in the C-terminal region of NKAP, chosen from DNA without regard to splicing. The other has all eight tumours with a missense variant at one of three PRPF8 positions that line the pocket around the 3′ splice site. Against other tumours of the same cancer type, the PRPF8 group has log odds ratios of 0.62 (0.51–0.72) at 3 nt and 0.32 (0.25–0.39) at 6–12 nt. The NKAP group shows the reverse, 0.14 (0.08–0.21) and 0.83 (0.74–0.91).

The crossing also holds for the three PRPF8 tumours found from DNA alone. They exceed the NKAP group at 3 nt by 0.30 (0.17–0.40) and fall below it at 6–12 nt by 0.67 (0.53–0.82). At 3 nt the effect is largest in one of the three, A5-A0GV. Nine of the 15 NKAP tumours lie above their control range at 6–12 nt (Fig. 2d).

For the groups as a whole the crossing measures 0.98 (0.83–1.11), more than in any of 400 random pairs of groups (Fig. 2e). The ranges at 3 nt and at 6–12 nt are therefore separable, and the shared tumour signature contains at least two patterns of distance.

### DHX8 restricts competing AGs mainly beyond 12 nt

Loss of the helicase DHX8 opens a third, more distant range (Fig. 3a). In H1299 cells six hours after DHX8 was degraded through an inducible tag (degron), use of AGs at 3 nt and at 4–5 nt is unchanged. AGs at 6–12 nt (the near range) are activated (0.63), and AGs at 13–20 nt (the far range) are activated most (2.33, about 10-fold higher odds). Two siRNAs in U2OS cells give 2.19 and 2.55 in the far range, and an siRNA in HCT116 cells gives 3.29.

**Fig. 3.**
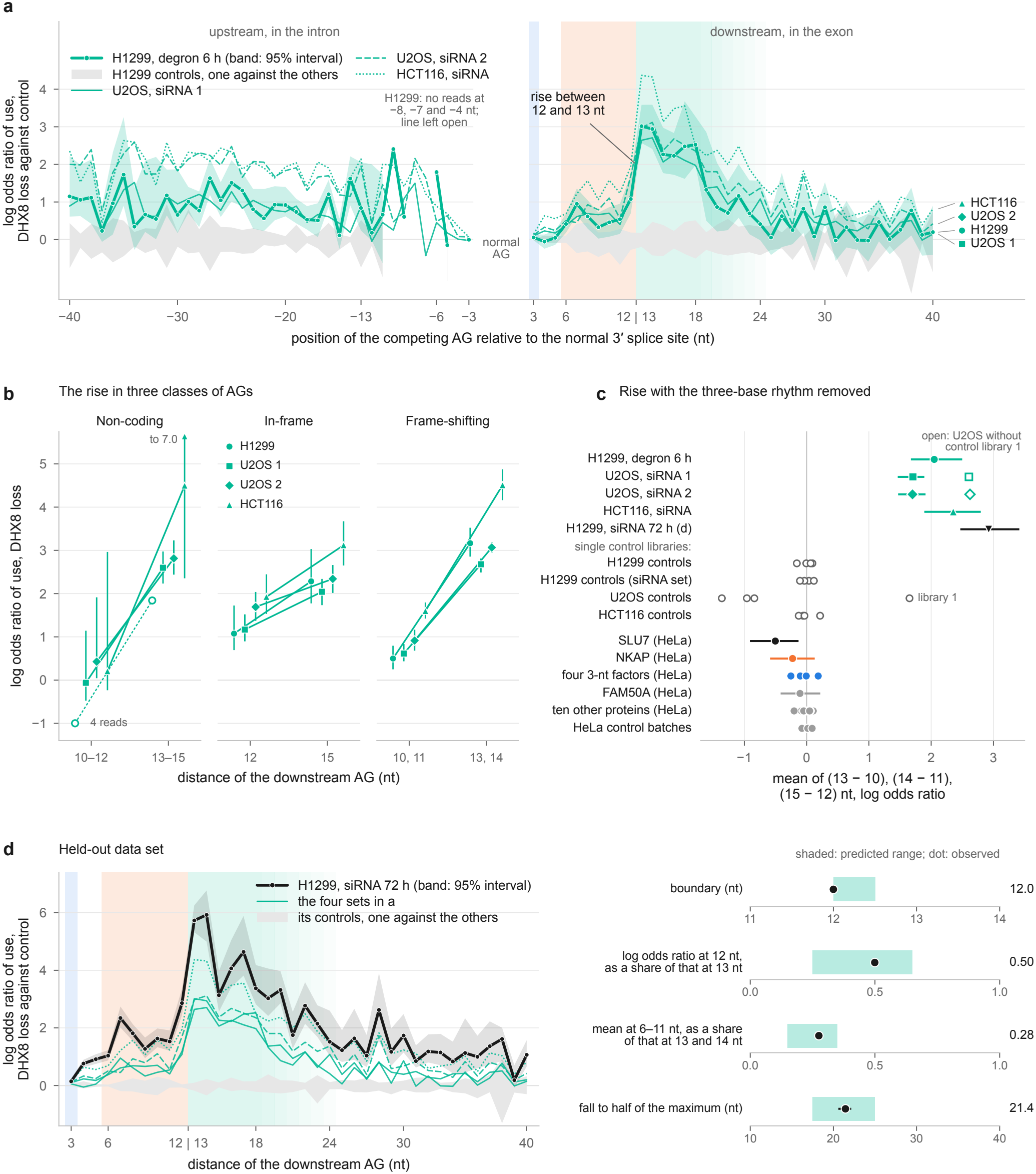
Loss of DHX8 activates AGs mainly from 13 nt downstream. Four libraries per condition in the DHX8 sets. **a**, Log odds ratio at each position from 40 nt upstream to 40 nt downstream. Thick line, H1299 degron at 6 h with its 95% interval (aqua band); thin lines, U2OS siRNA 1 (solid) and 2 (dashed) and HCT116 siRNA (dotted). Grey band, single H1299 controls against the others. The H1299 line is open where there are no reads (−8, −7 and −4 nt), and both bands are omitted from −10 to −4 nt because of few reads. Tints as in Fig. 1. **b**, Values at 10–12 and 13–15 nt for AGs in non-coding exons and, in coding exons, for AGs that keep or shift the reading frame. Open symbols, H1299 non-coding exons, drawn without interval because of few reads (4 and 227). Arrow, interval that continues to 7.0. **c**, Rise with the three-base rhythm of codons removed: mean of (13 − 10), (14 − 11) and (15 − 12) nt, for the DHX8 sets (aqua; black, the set in d), all 17 knockdowns of the HeLa series and five comparisons between HeLa control batches (several points in a row, one for each knockdown or comparison). Open grey circles, single control libraries against the other three. One U2OS control library gives 1.65; open aqua symbols, the two U2OS sets recomputed without it. **d**, The held-out data set: H1299 cells 72 h after transfection of a DHX8 siRNA. Left, its profile (black; grey band, 95% interval) with the four sets in a (aqua) and its single controls against the others (light grey). Right, four features of the profile; shaded, range predicted from the other sets; dots, observed values; bar, interval from the fit (profile likelihood; for the boundary narrower than its 0.25-nt grid). Bars in b and c, 95% intervals from 2,000 gene resamples.

In all four sets the largest increase between neighbouring distances up to 24 nt is from 12 to 13 nt (1.94, 1.45, 1.28 and 2.42). A curve with two edges describes the profile better than a gradual decay (Supplementary Fig. 1). With the smaller effect at 6–11 nt included as a shoulder, the fitted boundary lies at 12.0 or 12.25 nt in each set (Supplementary Figs 2 and 3a).

AG use follows the three-base rhythm of codons, so we separated competing AGs by their effect on the reading frame (Fig. 3b). For frame-shifting and non-coding AGs the rise lies between 10–12 and 13–15 nt, whereas in-frame AGs are partly activated at 12 nt. Non-coding AGs shift no reading frame, so nonsense-mediated decay does not explain the rise.

Comparing each distance with the one three bases closer removes the rhythm. The rise measured in this way is 2.05 (1.67–2.50) in H1299 and 2.35 (1.89–2.80) in HCT116 (Fig. 3c). In U2OS cells it is 1.71 and 1.70, and 2.61 and 2.62 when one outlying control library is left out (open symbols). The rise is specific to DHX8. It is absent after all 17 knockdowns of the HeLa series (−0.50 to 0.19) and in comparisons between HeLa controls (−0.08 to 0.09).

We then tested these observations on a held-out data set, H1299 cells 72 hours after transfection of a DHX8 siRNA. Three predictions were fixed before it was examined: where the response begins, which sites respond most strongly, and how the preference for AGs in a strong sequence changes.

All four features predicted for the profile were observed (Fig. 3d). AGs in the far range are activated by 3.90 (3.48–4.38), about 49-fold, and the largest increase is again from 12 to 13 nt. The boundary lies at 12.0 nt (predicted, 12.0 to 12.5), and the effect falls to half of its maximum at 21.4 nt (17.5 to 25).

DHX8 loss also activates AGs upstream of the normal site, in the intron (Fig. 3a). At 13–20 nt the effect is larger downstream in all five sets, and beyond 20 nt it is larger upstream (Supplementary Table 2; Supplementary Data 2). Intron retention rises as well, as reported for these data^20^ (log odds ratios 0.66–1.35).

An altered helicase acts differently from a missing one. In yeast, an ATPase-dead Prp22 restricts splicing to the upstream of two competing 3′ splice sites^21^. A weak allele of *mog-5* in *C. elegans* activates upstream AGs (0.45, 0.35–0.56, at 3–20 nt) rather than those 13–20 nt downstream (−0.13), in line with the original report^17^. Both leave an altered helicase in place and favour upstream sites, whereas depletion of DHX8 opens the range from 13 nt downstream.

### FAM50A protects mainly from 6 nt in tumours and in vivo

In HeLa cells, knockdown of FAM50A to 10% of its mRNA has a small effect (0.24 at 6–12 nt; Fig. 1b). The gene lies on the X chromosome and is silenced in a small number of tumours, which allowed us to ask at which distance its loss acts (Fig. 4a). In six tumours with a silenced gene the log odds ratios at 6–12 nt are 0.24 to 1.16, about 1.3- to 3.2-fold higher odds. Five of the six lie above their control range. Pooled, they give 0.53, and none of 200 random groups of control tumours reaches this value.

**Fig. 4.**
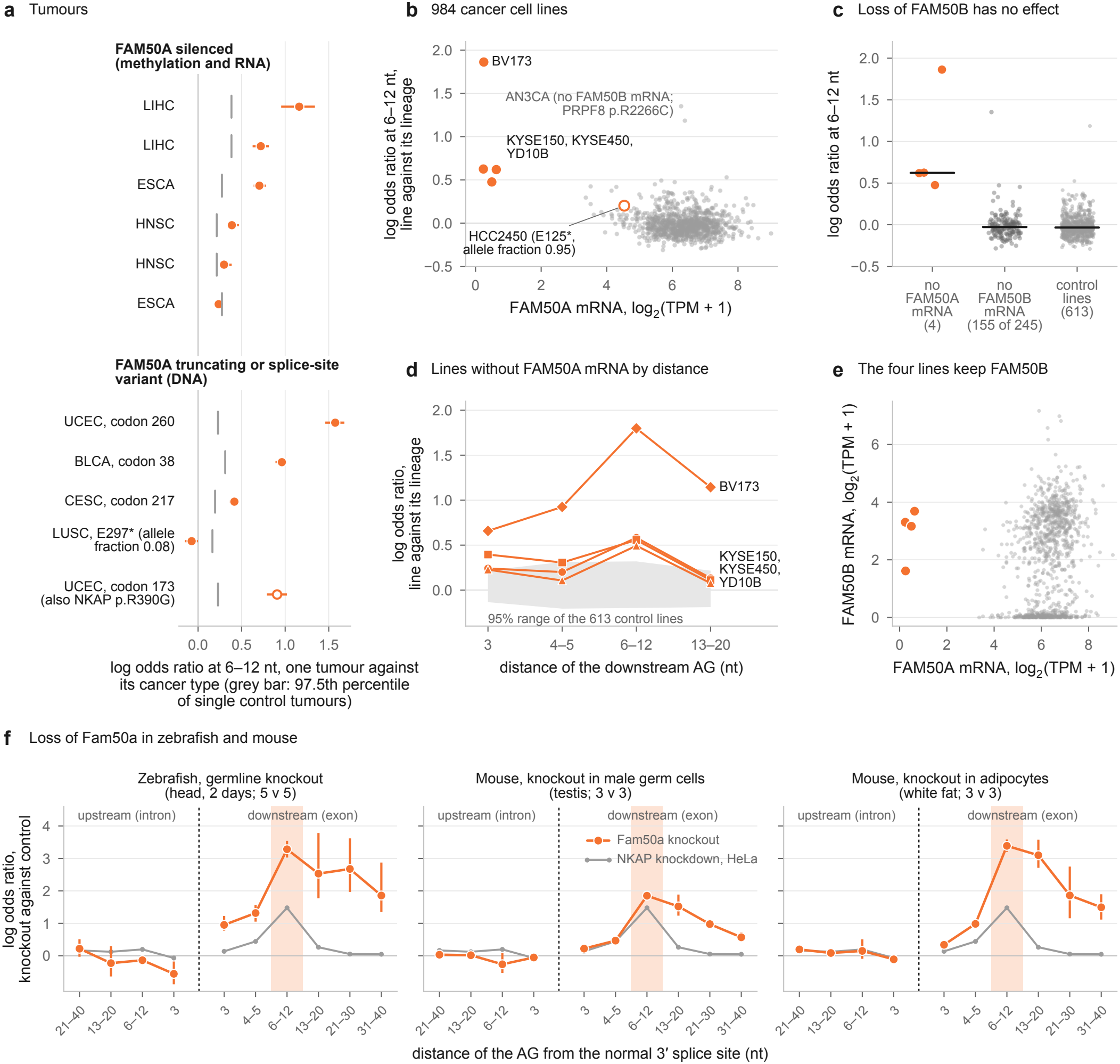
Loss of FAM50A activates AGs mainly from 6 nt downstream, in tumours, in cell lines and in vivo. **a**, Single tumours: log odds ratio at 6–12 nt against other tumours of the same cancer type (stratified, unlike Fig. 2d). Grey bar, 97.5th percentile of 100 single control tumours of the cancer type. Letters, TCGA cancer types. Top, six tumours with *FAM50A* silencing. Bottom, four with truncating or splice-site variants, of which three are above their control range. Open symbol, a tumour that also carries NKAP p.R390G and is not counted. **b**, 984 cancer cell lines: *FAM50A* mRNA against the log odds ratio at 6–12 nt relative to lines of the same tissue of origin (lineage). Orange, the four lines with almost no *FAM50A* mRNA (below one transcript per million); open circle, HCC2450 (FAM50A p.E125*); labelled grey point, AN3CA, which lacks FAM50B and carries PRPF8 p.R2266C. **c**, The same value for lines without FAM50A (4), 155 of the 245 lines without FAM50B and 613 control lines; bars, medians (the text gives pooled values). The highest point without FAM50B is AN3CA. **d**, Profiles of the four lines without FAM50A, shown without strata (diamonds, BV173; circles, KYSE450; squares, KYSE150; triangles, YD10B).

Three of four tumours with truncating or splice-site variants of *FAM50A* also exceed their control range. In the fourth, only 8% of the DNA reads carry the variant.

Among 984 cancer cell lines, four have almost no *FAM50A* mRNA (below one transcript per million). Together they give 1.15 at 6–12 nt, above all 300 random groups of control lines (Fig. 4b). The paralogue *FAM50B* is silenced in 245 lines. The 155 that could be compared with matched controls show no effect (0.006; Fig. 4c). The highest of them, AN3CA, also carries a *PRPF8* variant (p.R2266C). HCC2450, with a truncating *FAM50A* variant but retained mRNA, lies within the control range (0.20; Fig. 4b). The four lines without FAM50A all peak at 6–12 nt, BV173 most strongly (Fig. 4d). They express FAM50B (Fig. 4e), which therefore does not fully replace FAM50A.

Loss of *Fam50a* in vivo activates AGs at 6–12 nt far more strongly (Fig. 4f). We analysed a germline knockout of *fam50a* in zebrafish, the animal model of Armfield X-linked intellectual disability, in which changes at 3′ splice sites predominate^22^. Its single *fam50* gene corresponds to human FAM50A and FAM50B. We also analysed knockouts confined to mouse male germ cells or adipocytes.

At 6–12 nt the log odds ratios in these three sets are 3.28 (95% interval 3.03–3.54; about 27-fold higher odds), 1.85 (1.71–2.00) and 3.39 (3.20–3.58). AGs at 3 nt are activated less (0.95, 0.22 and 0.34), and those Grey, 95% range of the control lines. **e**, *FAM50A* and *FAM50B* mRNA across the 984 lines (TPM, transcripts per million); orange as in b. **f**, Loss of *Fam50a* in vivo, by zone upstream and downstream of the normal site. Left, germline knockout in zebrafish (heads, five libraries per arm). Middle and right, conditional knockouts in mouse testis and white fat (three per arm). Grey, NKAP knockdown in HeLa for comparison; shading, 6–12 nt. AGs 4–5 nt upstream have no reads in zebrafish and are omitted in all panels (Supplementary Data 2). Bars in a and f, 95% intervals. 6–20 nt upstream are not activated (Supplementary Table 3; Supplementary Data 2). In-frame and frame-shifting sites both respond. No paralogue remains to compensate, as zebrafish have a single gene and *Fam50b* junction reads are absent from both knockout tissues of the mouse.

In the zebrafish, downstream AGs that are rarely used in controls now take at least 10% of the reads of a splice site in 392 of 10,081 expressed genes with a competing AG (Supplementary Data 3). The mRNA of genes in which the main one shifts the reading frame is reduced by about 10% (log2 ratio −0.15, −0.18 to −0.11). That of genes with an in-frame AG is unchanged. In the mouse tissues both classes fall (Supplementary Table 3).

The effect extends beyond 12 nt. At 13–20 nt the three sets give 2.53, 1.52 and 3.10, and at 31–40 nt still 1.86, 0.57 and 1.49. The effect of FAM50A loss is therefore large from 6 nt, like that of NKAP, but it continues into the range of DHX8.

The same range appears in a plant. XCT, the *Arabidopsis* homologue of FAM50A, is known to influence the choice of 3′ splice sites^23,24^. In published libraries^25^, a strong *xct* allele activates AGs at 6–12 nt (1.02, 0.65–1.32) and at 13–20 nt (1.97, 1.05–2.88; largest control comparison 0.89). A weaker allele has a smaller effect at 6–12 nt (0.51, 0.12–0.78; Supplementary Table 4).

### Distance profiles are specific to second-step factor loss

We asked whether a general spliceosome defect, blocked mRNA decay or cellular stress produces the same profiles. Two contrasts show where an effect begins (Fig. 5a). The near contrast, the log odds ratio at 6–12 nt minus that at 4–5 nt, is high for an onset near 6 nt. The far contrast, 13–20 minus 6–12 nt, is high for an onset near 13 nt. NKAP has a near contrast of 1.04 and a far contrast of −1.21, and SLU7 has 1.62 and −1.47. The five DHX8 sets have far contrasts of 1.56–2.18.

**Fig. 5.**
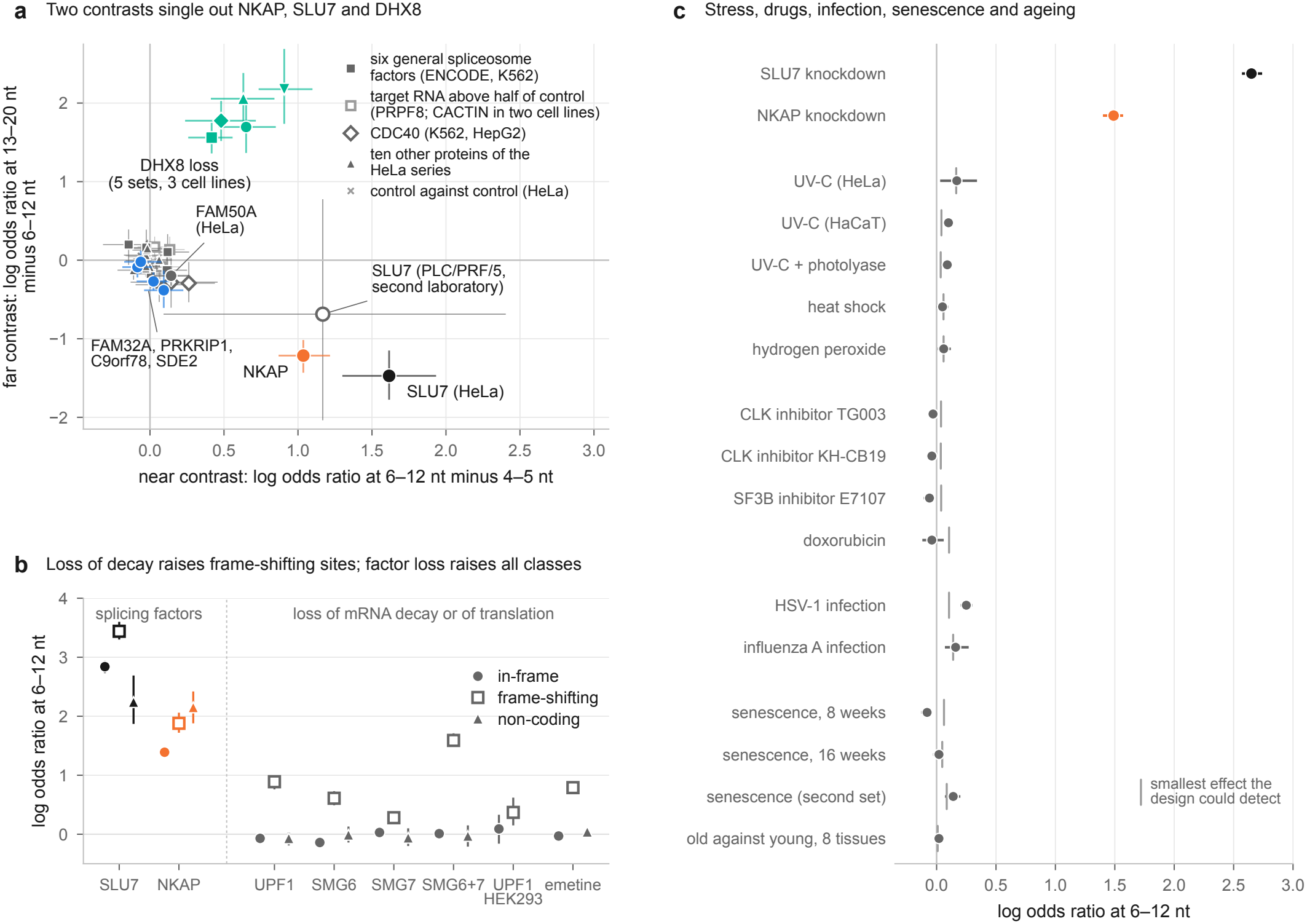
The distance patterns are specific. **a**, Two contrasts that show where an effect begins: log odds ratio at 6–12 nt minus that at 4–5 nt (near) against that at 13–20 nt minus that at 6–12 nt (far). Blue, FAM32A, PRKRIP1, C9orf78 and SDE2; orange, NKAP; grey filled circle, FAM50A in HeLa; aqua, DHX8 loss in H1299 (degron, circle; siRNA, inverted triangle), U2OS (square, diamond) and HCT116 (triangle); black, SLU7 in HeLa; open grey circle, SLU7 in PLC/PRF/5. Grey squares, the general spliceosome factors AQR, CDC5L, SNW1, RBM22, SNRNP200 and EFTUD2 (ENCODE, K562); open diamonds, CDC40 (K562; HepG2, where 59% of the RNA remained); grey triangles, the ten other proteins of the HeLa series; crosses, comparisons between HeLa control batches. Open grey squares, ENCODE sets in which more than half of the target RNA remained (PRPF8, CACTIN). Two to four libraries per condition. **b**, Log odds ratio at 6–12 nt for competing AGs that keep the reading frame (circles), shift it (open squares) or lie in non-coding exons (triangles), after knockdown of SLU7 (black) or NKAP (orange) and after knockdown of decay factors (HeLa unless marked) or inhibition of translation by emetine (HEK293T; grey). For UPF1 in HEK293 cells the two coding classes were measured. **c**, Log odds ratio at 6–12 nt under stress, drugs, infection, senescence and ageing, with the two reference knockdowns (SLU7, 2.65; NKAP, 1.49; stratified as in Fig. 2a). Grey ticks, smallest effect that each design could detect; eight values lie above their tick, the largest at 0.25. The ageing value is pooled over eight tissues and has no interval. Lines and bars, 95% intervals from gene resampling.

These patterns are specific. Among all 17 knockdowns of the HeLa series, only NKAP and SLU7 have a high near contrast; the other 15 lie between −0.11 and 0.14 (Supplementary Data 2). The far pattern is likewise particular to DHX8. After knockdown of four other spliceosomal helicases, DDX41, DHX35, AQR and SNRNP200, the far contrast lies between −0.31 and 0.15.

Knockdown of general spliceosome factors or CDC40 (K562 or HepG2 cells, public ENCODE data) also leaves both contrasts within about 0.3 of zero (Supplementary Table 5). The 3-nt factors stand out by their effect at 3 nt itself (Figs 1b,c and 2a,b).

Loss of mRNA decay gives a different signature (Fig. 5b). When nonsense-mediated decay or translation is inhibited, only frame-shifting AGs are activated, in all six comparisons (0.28 to 1.59; other classes, −0.14 to 0.09). NKAP and SLU7 knockdowns activate all three classes, in-frame, frame-shifting and non-coding. None of 14 comparisons under stress, drugs, infection or senescence has the near contrast of NKAP or SLU7. Neither these nor ageing activate AGs at 6–12 nt by more than 0.25 (Fig. 5c). The distance profiles are therefore specific to the loss of particular factors.

Independent knockdowns reproduce the main effects. In a second laboratory, SLU7 knockdown in PLC/PRF/5 liver cells reproduces the effect at 6–12 nt (2.95, 95% interval 2.19–3.96). Knockdowns of three 3-nt factors in other laboratories reproduce the effect at 3 nt, each above its controls (0.46 for C9orf78, 0.13 for FAM32A, 0.75 and 0.24 for two siRNAs against SDE2). AGs at 6–12 nt are activated as well (0.20 to 0.43).

Two shRNAs against CDC40 in H460 cells activate AGs both at 3 nt (0.55 and 0.69) and at 6–12 nt (0.72 and 0.90; all controls at most 0.32; Supplementary Data 2).

### NKAP and DHX8 differ in target sites and AG preference

We compared the sites that respond in the near and far ranges, using 614 normal sites measurable in all six comparisons (four DHX8 sets, NKAP and SLU7). Per 10,000 reads, DHX8 loss adds 23 to 58 in the far range and 4 to 10 in the near range (Fig. 6a). NKAP and SLU7 knockdowns do the reverse, with 22 and 111 in the near range and at most 3 in the far range.

**Fig. 6.**
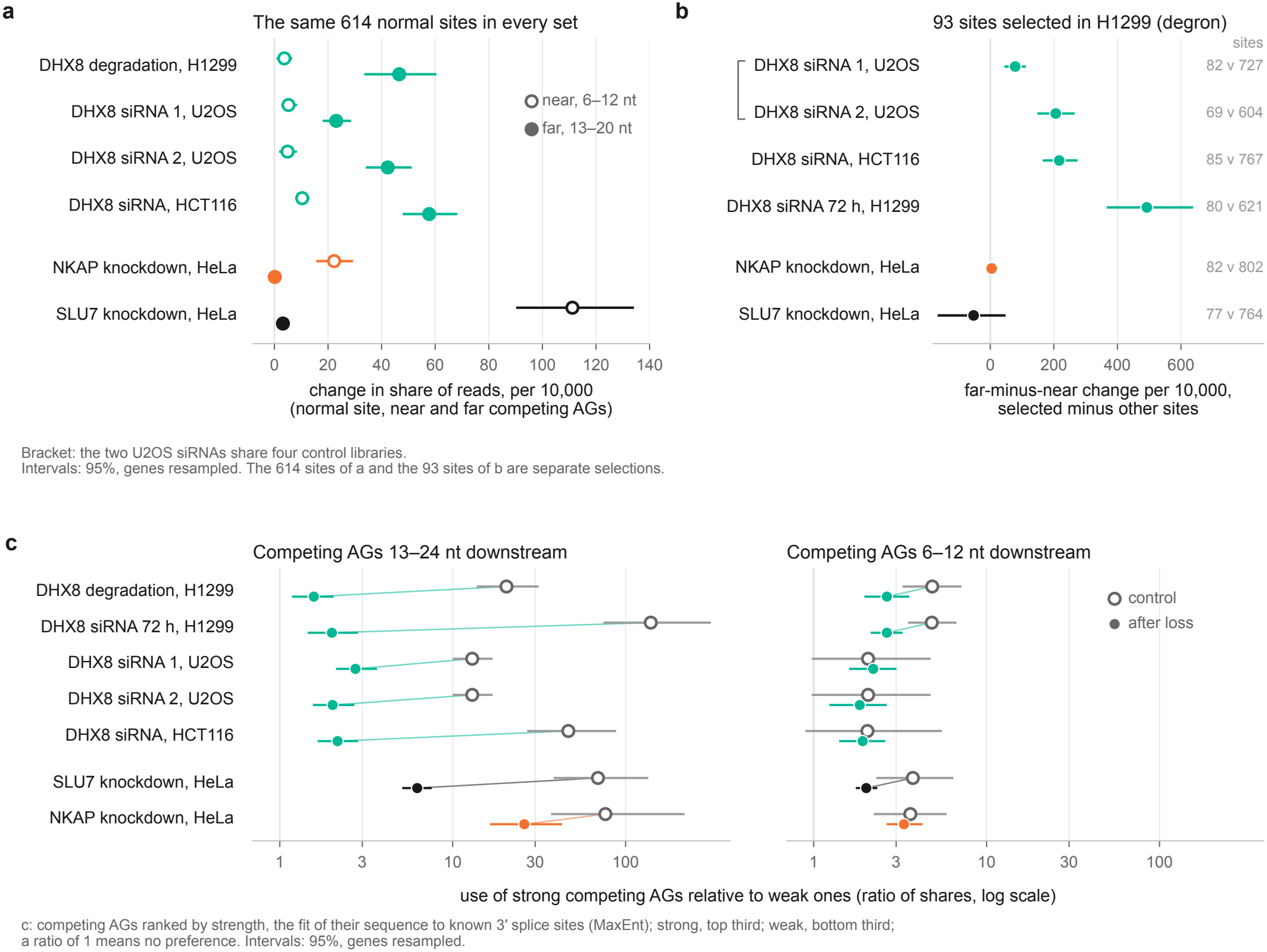
Loss of NKAP and loss of DHX8 affect different sites and different AGs. Aqua, DHX8 loss; orange, NKAP knockdown; black, SLU7 knockdown. **a**, Change in the share of reads, treatment minus control, per 10,000 reads at the normal site and its competing AGs, for 614 normal sites (492 genes) measurable in all six comparisons. Open symbols, AGs 6–12 nt downstream (near); filled symbols, 13–20 nt downstream (far). **b**, The 93 of 926 sites with the largest far-range response to DHX8 degradation in H1299, measured in the other data sets: change in the share of reads, far minus near range, of these sites minus that of all other measurable sites. Numbers at right, selected and other sites measurable in each set. The siRNA set at 72 h is the held-out set. **c**, Preference for strong over weak competing AGs, as the share of reads at the strongest third of sites divided by that at the weakest third; 1 means no preference. Competing AGs preceded by C or T were divided by strength, the fit of their sequence to known 3′ splice sites (MaxEnt score), with cut points set from sequence alone. Open symbols, control; filled symbols, after loss; lines join the two. Left, AGs 13–24 nt downstream; right, 6–12 nt. The two U2OS siRNAs share four control libraries. Bars, 95% intervals from gene resampling.

DHX8 loss affects the same sites in other cells (Fig. 6b). Of 926 sites measurable in H1299, the 93 with the largest far-range response to DHX8 degradation were examined in the other data sets. The response is the change in the share of reads, far minus near range. It exceeds that of all other sites by 78 and 206 per 10,000 reads with the two siRNAs in U2OS and by 217 (165–275) in HCT116. In the held-out set, where 80 of them can be measured, the difference is 493 (366–638), as predicted. These sites are particular to DHX8, as they do not stand out after NKAP or SLU7 knockdown.

Loss of DHX8 also changes which AGs are used (Fig. 6c). We divided competing AGs at 13–24 nt into thirds by strength, the fit of their sequence to known 3′ splice sites^26^. In control H1299 cells the strongest third is used 20.5 times as often as the weakest. After DHX8 loss the ratio is 1.57 (1.18–2.05) in H1299 and 2.16 (1.66–2.84) in HCT116.

In the held-out set the ratio falls, as predicted, from 140 (74–312) to 2.00 (1.45–2.83), and reads at the weakest third rise from 27 to 13,502. Of these, 13,317 lie at AGs without a single read in the controls. In all five sets the ratio falls but stays above 1 (no preference).

All three predictions fixed in advance were thus met: the boundary near 12 nt (Fig. 3d), the responsive sites (Fig. 6b) and the fall in preference for strong AGs (Fig. 6c).

For NKAP the ratio at 6–12 nt is 3.6 before knockdown and 3.3 after. At 13–24 nt, where its knockdown activates few AGs, it falls from 76 to 26. SLU7 knockdown lowers the ratio at both distances, from 3.7 to 2.0 and from 69 to 6.2.

NKAP loss thus activates weak and strong AGs in its range by about the same factor, whereas DHX8 loss activates weak AGs by a larger factor. Relative to the reads at their normal sites, weak AGs then gain 91% as much as strong ones after degradation of DHX8 in H1299 and 48–62% as much in the other four sets (Supplementary Data 4).

If the exon advances through the catalytic centre in one direction, a nearer AG is met before a farther one and should shield it. We tested this at sites with one competing AG at 4–12 nt and a second at 13–24 nt (Supplementary Data 4). After loss of *Fam50a* in zebrafish and mouse, the farther AG gains only 0.18 to 0.27 times as many reads as a matched AG without a nearer competitor. After SLU7 loss it gains 0.54 times as many (0.37–0.78). The nearer AG gains at least as much as it would alone (1.09 to 1.56 times).

DHX8 loss activates mainly the farther AG, which then gains about as much as a single one (0.91 times, 0.78–1.05, five sets together). When both competing AGs lie at 13–24 nt, the farther one gains only 0.76 times as many reads (0.58–0.98), and the nearer one is unaffected (0.99, 0.85–1.16). A nearer AG that is itself activated thus partly shields a farther one, as the AG nearest the branch point does in extracts^1,2^.

NKAP and DHX8 thus differ in range, target sites and treatment of weak AGs. What sets the position at which one range ends and the next begins?

### The boundary near 12 nt aligns with the PRPF8 channel

We first located the boundary from the sequencing data alone, by fitting curves to the profiles (Supplementary Fig. 3a). The NKAP effect falls to half of its maximum at 10.7 nt (interval from the fit, 10.1–11.2; from resampling of genes, 10.0–11.6). The DHX8 effect in H1299 rises to half of its maximum at 12.2 nt (11.8–12.4; 11.2–12.4), and the two positions are distinct (a shared one fits worse; Methods). The rise is 1.5 nt wide (0.2–3.6; Supplementary Fig. 3b).

From which point is this distance measured? On the intron side the distance from the branch point matters^12^, and proofreading by Prp22 has been proposed to sense it^17^. We divided sites into four groups by this distance, with medians of 20, 23, 26 and 30 nt. If the branch point were the origin, the boundary would shift by one nucleotide per nucleotide (slope −1). Instead it lies at 12.5, 11.5, 12.5 and 11.5 nt (slope −0.06, −0.10 to 0.05; Supplementary Data 4). The DHX8 boundary is therefore measured from the normal AG, which is docked in the catalytic centre, and can be followed along the exon in the structures.

In the human C* complex, which is poised for exon ligation, the 3′ exon has coordinates only for nucleotides +1 to +12 (PDB 7W5B)^7^ (Fig. 7a,b; Supplementary Movie 1). PRPF8 lies within 2.5–4.4 Å of each of them. SLU7 reaches only the last two. Apart from FAM32A, which lies 8 Å from +1, no other modelled protein comes within 10 Å of the exon. The modelled part of NKAP is 14 Å away and contacts PRPF8 and SLU7 at the channel exit (Fig. 7c)^5^. FAM32A lies beside the docked AG (5.2 Å), whereas PRKRIP1, C9orf78 and SDE2 are at least 24 Å from the exon in all models with a docked AG (Supplementary Data 5).

**Fig. 7.**
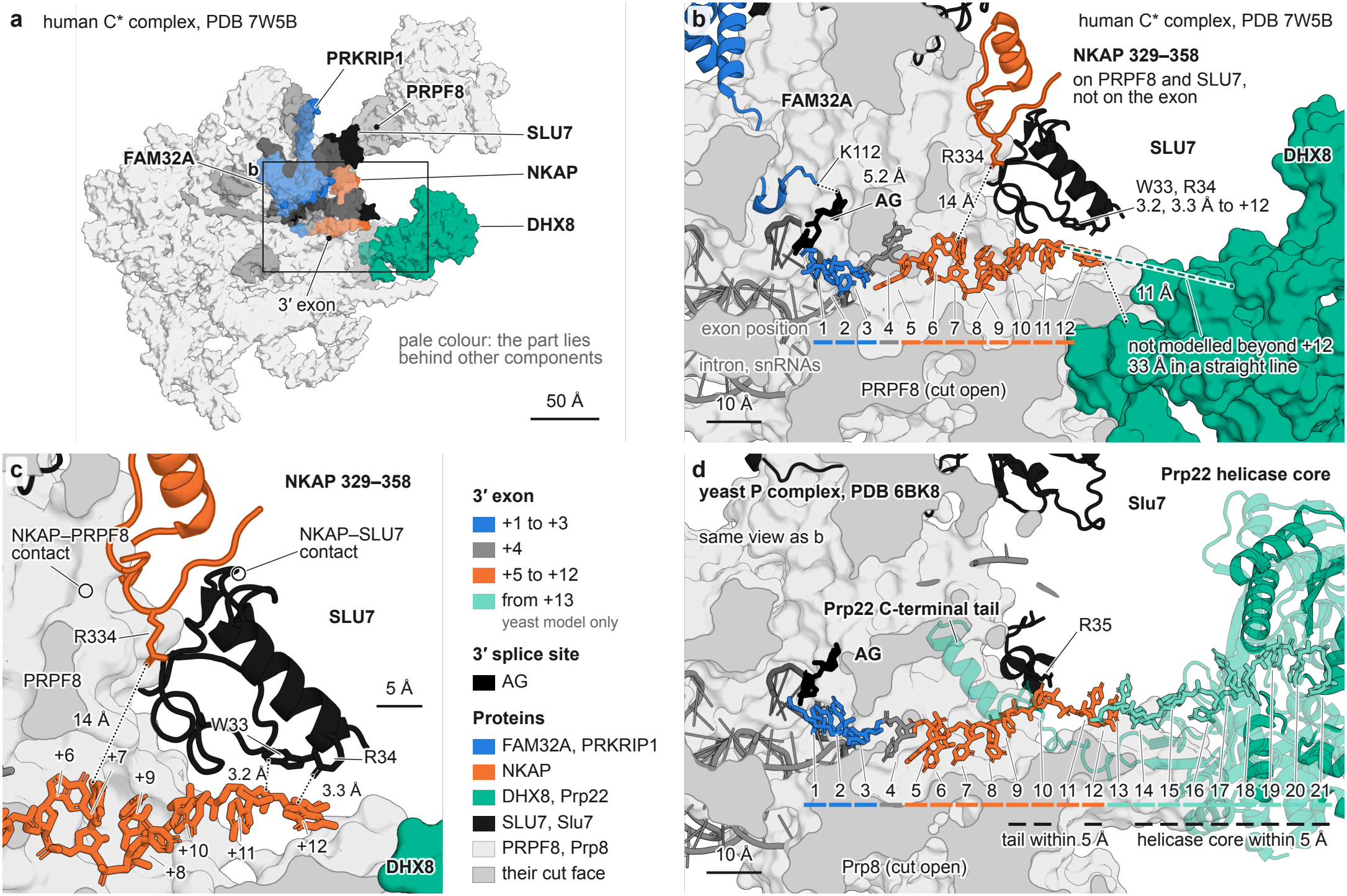
Where the second-step factors sit relative to the modelled 3′ exon. **a**, Human C* complex, poised for exon ligation (PDB 7W5B, 4.3 Å), all modelled chains as surfaces (colours, key in c; PRPF8 mid grey, other proteins light grey, RNA grey). Box, field of b. **b**, The 3′ exon in the PRPF8 channel. Everything in front of a plane through the exon centre was removed; the exon is drawn in full. Nucleotides are numbered from the first one after the AG. Orange begins at +5 because an AG at 6 nt occupies +5 and +6. PRPF8 is within 5 Å of each of the twelve modelled nucleotides, and SLU7 W33 and R34 are 3.2 and 3.3 Å from +12. The nearest atom of NKAP (modelled part, residues 329 to 358) is R334, 14 Å from the exon; FAM32A K112 is 5.2 Å from the A of the AG, and the nearest atom of DHX8 11 Å from +12. The entry has no exon coordinates beyond +12. The dashed line is not RNA but the straight line (33 Å) from +12 to P1137 of DHX8, the nearest residue of the site that corresponds to the RNA-binding site of Prp22. **c**, Channel exit enlarged from b. Dotted lines, nearest heavy-atom distances; circles, closest modelled atom pairs of NKAP with PRPF8 and SLU7. **d**, Yeast P complex, after ligation (PDB 6BK8, 3.3 Å), in the view of b, after superposition of Prp8 on human PRPF8 (853 Cα pairs, r.m.s.d. 0.99 Å). R35 of Slu7 is 3.6 Å from +10. The exon is modelled to +21; bars mark nucleotides within 5 Å of the C-terminal tail and of the helicase core of Prp22. Scale bars, 50 Å (a), 10 Å (b, d), 5 Å (c).

In the human P complex, which follows ligation (PDB 9FMD)^27^, the distance to the last three intron nucleotides is 3.0 Å for FAM32A. It is 14 Å for PRKRIP1, which lies between PRPF8 and the U2 snRNA^6^, and 43 Å for C9orf78, which is bound to SNRNP200^19^. FAM50A contacts DHX8 there, as it does in a C* complex (PDB 8C6J)^8^.

DHX8 is 11 Å from +12 in 7W5B, where its C-terminal tail is not modelled. Two other structures show how RNA continues from the channel into the helicase. In the yeast P complex the exon itself is modelled to +21 (Fig. 7d)^28^. Contacts with Prp8 extend to +14, the tail of Prp22 reaches +9, +10 and +12, and its core lies within 5 Å of +14 to +21.

In the human C* complex 8C6J, 23 nucleotides of an intron take the path of the 3′ exon through the channel to the helicase^8^. Measured nucleotide by nucleotide from the place of +1 (Fig. 8), PRPF8 contacts this RNA (within 5 Å) as far as nucleotide 15 and SLU7 contacts nucleotides 10 to 13. The tail of DHX8 lies within 5 Å of nucleotides 9 to 12, and its helicase core within 5 Å of nucleotide 15 and of 17 to 23. SDE2 lies beside the catalytic centre, 2.9 Å from this RNA, and NKAP comes within 4.4 Å of the intron outside this path.

**Fig. 8.**
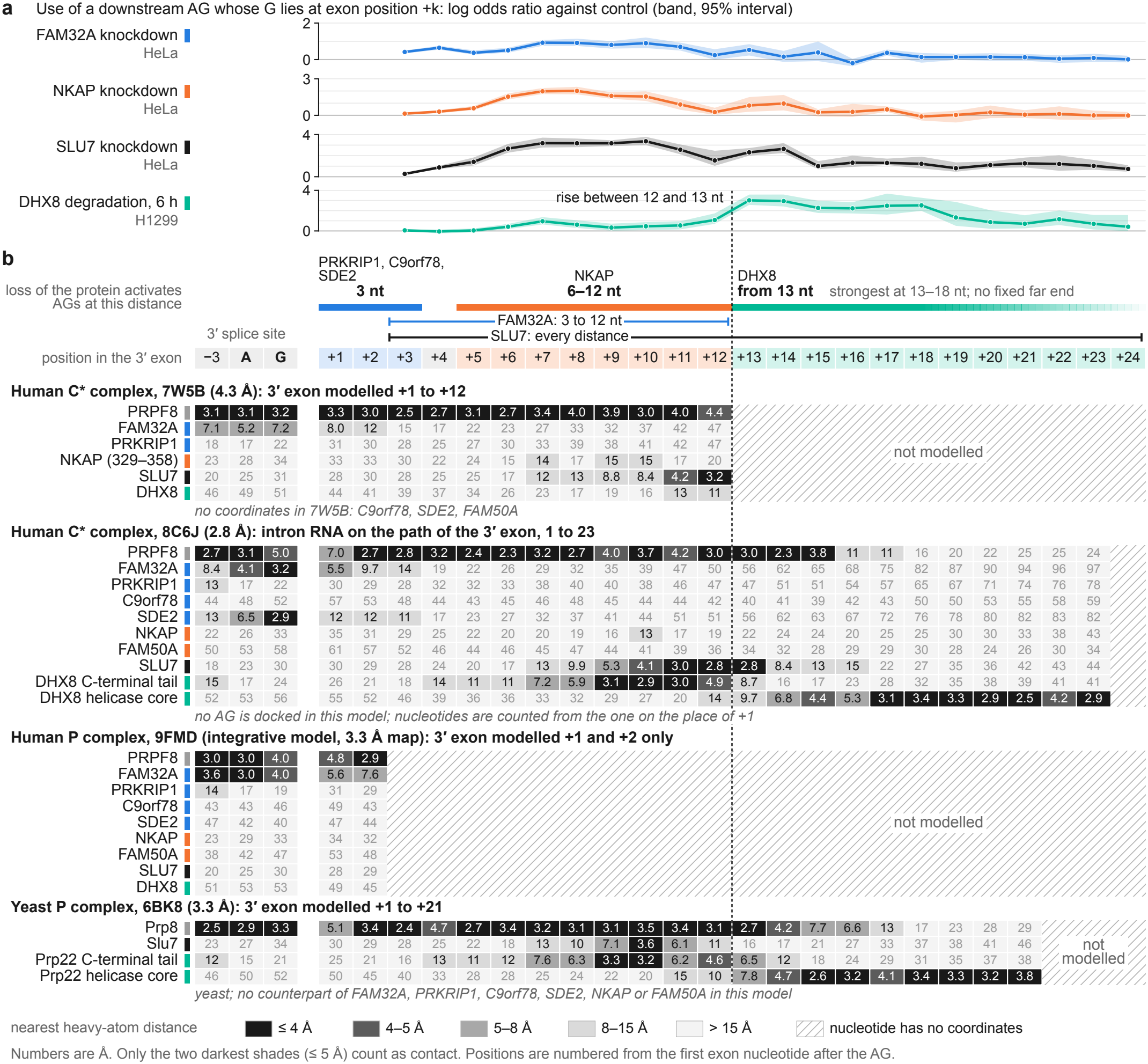
Functional profiles and structural distances on one coordinate, the position in the 3′ exon. **a**, Log odds ratio of a downstream AG at distance k after knockdown of FAM32A, NKAP or SLU7 (HeLa) and after 6 h of DHX8 degradation (H1299); bands, 95% intervals. Each value is plotted above exon position +k, the position of the G of that AG; profiles start at 3 nt. The vertical scale differs between rows; grid lines are one unit apart. The dashed line marks the boundary, the rise of the DHX8 profile between 12 and 13 nt, and continues through b. **b**, Nearest heavy-atom distance between each protein and each nucleotide (three intron positions, then exon +1 to +24) in two human C* complexes (PDB 7W5B and 8C6J), the human P complex (PDB 9FMD, an integrative model) and the yeast P complex (PDB 6BK8). Only the two darkest shades (at most 5 Å) count as contact. Hatched cells are not modelled. The human exon is modelled to +12 in 7W5B and to +2 in 9FMD. In 8C6J an intron without a docked AG takes its path. Its nucleotides are counted from the one on the place of +1; after superposition on 7W5B, nucleotide 11 lies on the place of +12. Bars give the AG distances activated by loss of the named proteins, drawn over the exon positions that these AGs occupy, so that the bar of 6–12 nt begins at +5; the bar of 3 nt covers +1 to +3; thin lines mark FAM32A and SLU7. They summarise functional data, not structural measurements.

Function and structure can now be read on one ruler (Fig. 8a,b). When the normal AG is docked, a competing AG within 12 nt lies inside the channel as modelled with the human exon. The yeast exon and the intron RNA in 8C6J stay in contact with the channel for two or three more nucleotides, so the structures place its exit after 12 to 15. The FAM32A and NKAP profiles cover this stretch. The DHX8 profile rises from 12 to 13 nt, near the place where the RNA leaves the channel and the helicase begins to engage it (Supplementary Table 6).

Crosslinking in yeast places the helicase on the same stretch. Prp22 contacts nucleotides 10–25 of the exon before and after ligation^29^, which covers the range of DHX8 found here.

## Discussion

Fidelity at the human 3′ splice site is organised in space. Loss of second-step factors was known to shift splicing to downstream AGs, often 3 nt away in HeLa cells^8^ and 5–12 nt away in tumours^11^. The path of RNA from the PRPF8 channel to the helicase had also been traced^8,28^. Here we show that different factors protect different ranges. The ranges of NKAP and DHX8 meet where the exon leaves the channel, at a distance counted from the docked AG.

The initial selection of the first AG is understood in outline. After the first step the intron is searched downstream from the branch point, so the nearest AG arrives first^1,30^. It docks by pairing with the first nucleotide of the intron and with the branch point adenosine^28,31^. During assembly, AQR, SYF1 and SYF3 correct misrecognised 3′ splice sites^32^; AQR knockdown shows no range along the exon (Fig. 5a; Supplementary Table 5). Docking is reversible^21,31^, so the spliceosome must also keep a competing AG from replacing the normal one. Our results suggest that this second task is divided along the exon.

The ranges point to two ways of protecting the normal site. Near the catalytic centre the exon is confined. FAM32A reaches the docked AG, with SDE2 and PRPF18 beside it^10^, and NKAP braces SLU7 against PRPF8 at the exit of the channel^5^. NKAP loss activates weak and strong AGs alike, as expected when a restraint loosens.

Beyond the channel, confinement gives way to proofreading. DHX8 loss activates weak AGs by the larger factor, as expected when a rejection step fails. Yeast Prp22 rejects suboptimal 3′ splice sites before ligation^21,33^. After ligation it releases the mRNA, which requires more than 13 nucleotides of exon^34^, a length close to the start of the DHX8 range in human cells.

Some factors act across these segments. SLU7 forms the largest interface with PRPF8 of the proteins studied (Supplementary Data 5), and its loss may displace FAM32A and NKAP together. FAM50A contacts DHX8, which may explain why its range runs from that of NKAP into that of DHX8. PRKRIP1 and C9orf78 lie far from the exon, so their effect on the nearest AGs is likely to be indirect.

The key components and the range of FAM50A are conserved in animals and plants. Homologues of all 16 second-step and associated factors examined are present in mouse, zebrafish, fly and worm, and of at least 15 in *Arabidopsis*. Only five are found with confidence in budding yeast (Supplementary Data 5). The 12 NKAP residues that touch PRPF8 are on average 97% identical between human and the homologues from mouse to *Arabidopsis*, compared with 49% in the rest of the protein.

The model also bears on human disease. *NKAP* and *FAM50A* are X-linked, so a single variant or silencing event can remove the only active copy. Germline variants of *FAM50A* cause Armfield X-linked intellectual disability^22^, and variants of *NKAP* cause a related syndrome^35^. Most coding sites that respond to NKAP loss keep the reading frame: of 259 at 6–12 nt, 182 predict proteins shorter by two to four amino acids (Supplementary Data 3).

A variant can also create a new AG near a 3′ splice site. Its effect may then depend on its distance and on the state of the protein that guards that distance, as well as on its sequence.

The model makes a direct prediction. Moving one competing AG nucleotide by nucleotide from 9 to 16 nt, with its local sequence kept, should transfer its dependence from NKAP to DHX8 near 12 nt. A human structure with more than 12 nucleotides of 3′ exon would show directly how it passes from the channel to DHX8.

Competing AGs at 3, 9 and 15 nt are thus excluded mainly by different parts of the spliceosome, and the position of a competing AG reveals how the normal site is protected. More broadly, errors mapped along a nucleic acid provide a functional ruler for any molecular machine that threads it. Here they suggest how the spliceosome reads a signal of two nucleotides with single-site precision.

## Methods

### Data sets

Only public, open-access data were used. Supplementary Data 1 lists the runs of every perturbation set and the sources of the tumour, cell-line and tissue data. The genome was hg38 with the GENCODE v46 basic annotation^36^.

The HeLa knockdowns come from a published siRNA series (GSE198614)^8^. We analysed all 17 knockdowns, each with the control siRNA of its batch (five batches). The DHX8 sets (GSE294344)^20^ had four replicates per arm. They were a degron in H1299 cells (6 h against vehicle), two siRNAs with shared controls in U2OS cells, one siRNA in HCT116 cells, and one siRNA in H1299 cells at 72 h. The last set was held out for testing. Both HCT116 arms carried an uninduced wild-type DHX8 construct.

Knockdowns from other laboratories, with three libraries per arm, were SLU7 in PLC/PRF/5 cells (GSE246237)^37^, C9orf78 (GSE176517)^19^ and FAM32A (GSE298809)^38^ in HEK293T cells, SDE2 in HeLa cells (GSE143258)^39^ and CDC40 in H460 cells (PRJNA1097204)^40^. ENCODE knockdowns^41^ covered nine proteins in K562 and two in HepG2 cells, each with two replicates and a matched control experiment.

Junction counts of 33 TCGA projects^42^, of the CCLE cell lines (SRP186687)^43^ and of GTEx v8 tissues^44^ came from recount3^45^. Somatic variants came from the public MC3 file^46^ and cell-line annotation from DepMap 24Q4^47^.

### Counting reads at every AG

In the knockdown and degron sets, splice-site use was counted in raw reads by exact matching of 30-nt probes. The probe panel was built from the junction counts of three TCGA projects (CESC, UCS and READ). For each donor, the most-read annotated GT-AG acceptor was kept if it had at least ten reads per sample and half of the reads of the donor.

Every genomic AG within 40 nt of such an acceptor, upstream or downstream, received one probe. It joins the last 15 exonic nucleotides before the donor to the 15 nucleotides after the AG. The panel holds 488,869 probes, 92,634 for normal sites and 396,235 for competing AGs. Pairs were used when both probes were unique within it on both strands.

In the HeLa series both mates were counted. For Fig. 2 the first five million pairs of each run were analysed first; later reads were held out. Supplementary Table 1 gives the mates counted in the other sets.

### Normal sites and competing AGs

The normal site of a donor is its main expressed 3′ splice site. A competing AG at distance k is a genomic AG whose G lies k nt downstream of the G of the normal AG, whether or not any read supports it.

In the read counts, the normal site needed at least 50 reads in the pooled controls and no fewer than any of its competing AGs. Each donor of the panel was counted with its own probes, including donors that share a normal AG. In the junction counts, the normal site was the most-read junction of the donor in a reference pool of controls, with at least 50 reads. When several donors there led to the same pair of AGs, the one with most reads at the normal site was kept. Both used chromosomes 1–22 and X. Tests by zone used 3–20 nt, and those on the strength and order of AGs reached 24 nt; values beyond and upstream are descriptive.

### Log odds ratios

For each competing AG, the reads at the AG and at its normal site were compared between the perturbed group (a and b) and the controls (c and d), without read threshold or pseudocount. In tumours and cell lines, each project or lineage gave its own table. Tables were combined into the Mantel-Haenszel log odds ratio^48^, ln[sum(a d / n) / sum(b c / n)] with n = a + b + c + d. They were grouped by distance (3, 4–5, 6–12 and 13–20 nt). Unless stated otherwise, values are for AGs preceded by C or T.

The per-distance estimator pools all tables at one distance or in one zone. It applies to Figs 1b,c, 3, 4f, 5a and 8a and to the values quoted for the knockdown and degron sets.

The stratified estimator applies to Figs 2a–c,e, 4a–c and 5b,c. It divides competing AGs into five strata by their baseline share in controls, the reads at the AG over those at the AG and its normal site (0; above 0 to 0.1%; 0.1% to 1%; 1% to 10%; above 10%). The strata were combined with inverse-variance weights, and each needed at least 30 downstream reads in the perturbed group.

In the read counts both estimators rotate the controls. Each control replicate in turn was set aside, sites with at least 50 reads in it were used, and the other replicates served as controls; the tables of all rounds were then combined. In the stratified estimator the replicate set aside also defined the strata. In the junction counts the strata came from 14 TCGA projects without a tumour of the NKAP or PRPF8 group.

A result was accepted only if it also held without the gene of largest weight.

### Intervals and null comparisons

Intervals are the 2.5th and 97.5th percentiles of 2,000 resamples of genes, with 100-kb bins outside genes. Some null comparisons used 500 resamples, and the windows of Supplementary Fig. 3, which are refitted to every resample, used 200. Each estimate was also compared with a null, the same calculation between unperturbed samples. For HeLa these were the control batches against one another, and for ENCODE pairs of control experiments. For DHX8 they were the 36 balanced exchanges of labels and the six splits of the controls. For tumours and cell lines they were random groups of controls of the same size and the same cancer types or lineages.

A HeLa zone was counted as raised when the lower bound of its interval exceeded the largest null value, and as unchanged when the upper bound was below ln 1.5. Results were judged by these null comparisons and by replication in independent data, not by thresholds on single P values. The crossing in HeLa cells was repeated on the reads that the first analysis had not used (Fig. 2b).

### Crossing of profiles

The crossing of two knockdowns was tested with common baseline-use strata and weights. Each knockdown was measured at the sites expressed in its own control batch. The strata that passed the read threshold in both knockdowns were combined with one set of weights, the inverse of their summed variances at 3 nt and 6–12 nt, so a value depends on its pairing. The lower bounds of the differences at 3 nt and at 6–12 nt both had to exceed twice the null bound. The crossing held with new control strata and without the junctions reported in the source study.

### Held-out test of the DHX8 pattern

The tests and the code were fixed before the reads of the H1299 siRNA set were evaluated, and each test was run once. Four features of the profile had to fall within ranges taken from the other DHX8 sets (Fig. 3d).

Fig. 6a,b use normal sites with competing AGs in both ranges, near and far, and at least 20 reads in every library. For Fig. 6b the normal site was the most-used one, with at least 50 reads, in both arms together. The share of a range is its reads over those at the normal site and at the AGs of both ranges. The response of a site is the change of the far share minus that of the near share. The 93 sites with the largest response to DHX8 degradation in H1299 were compared with the 833 others (80 and 621 in the held-out libraries). Their difference in the far-minus-near change ranked first among all 70 relabellings of the eight libraries (one-sided). The third test required the ratio of strong to weak AGs to fall after DHX8 loss.

### Tumour groups

The NKAP and PRPF8 groups were drawn from the MC3 variants alone (barcodes in Supplementary Data 1). The 15 NKAP tumours have a missense or in-frame variant at residues 330–402 with an allele fraction of at least 0.15, or a truncating variant at residues 398–415. Carriers first noticed through their RNA, and one tumour whose profile had been examined before, were excluded. The PRPF8 group holds all eight tumours with a missense variant at Q1575, R1832 or W1839. Five of them had first been noticed through their RNA, so the three found from DNA alone were also analysed separately.

Both groups come from the public TCGA data, in which the shared signature was also reported^11^. Controls were the other tumours of the same projects. For single tumours, up to 150 random controls per project gave the control range (97.5th percentile).

FAM50A-silenced tumours had a promoter beta value above 0.25 in males or 0.65 in females and an RNA z score below −2.5 within their cancer type. Six tumours met this rule, one of them after its sex had been corrected from the clinical record; its promoter beta value exceeds the median of 19 neighbouring Xq28 promoters by more than 0.20. Pooled values were compared with 200 random control groups. Four tumours selected by promoter methylation alone, one of them also in the first set, point the same way (0.37 at 6–12 nt; 8 of 200 random groups reach this value).

Six tumours with a deep-deletion call for *FAM50A* (GISTIC score −2) retained a copy of the gene and its mRNA, and their values were −0.05 to 0.17.

### Cell line groups

Groups were defined from DepMap tables alone. A line lacked FAM50A when its expression was below 1.0 log2(TPM + 1) and at least 3.0 below the median of its lineage. It lacked FAM50B when FAM50B was below 0.2 with FAM50A expressed. Control lines expressed both genes and had no truncating or splice-site variant of *FAM50A*, *FAM50B*, *NKAP*, *SLU7* or *PRPF8* and no hot-spot variant of *SF3B1*, *U2AF1*, *SRSF2* or *ZRSR2*.

Each group was compared with the controls of its lineages (at least six each) and with 300 random control groups of the same lineages. The FAM50B comparison could detect a log odds ratio of 0.05.

### Mutants in other species

The zebrafish *fam50a* knockout (GSE145711)^22^ comprised embryo heads 2 days after fertilisation, in five pools of 20 per genotype. The mouse *Fam50a* knockouts were in germ cells (testis; GSE236388)^49^ and adipocytes (white adipose tissue; GSE267815). The *C. elegans* set (GSE245899)^17^ compared a weak *mog-5* allele with the wild type in L3 larvae, and the *Arabidopsis* set (GSE67813)^25^ compared *xct-2*, *xct-1* and *xct-2* carrying fission yeast *xap5* with the wild type.

Probes were built from the annotated introns of each species. For zebrafish and mouse (Ensembl release 110), probes of low complexity or present in the genome as contiguous sequence were dropped, and normal sites needed at least half of the reads of their donor. These two species were analysed with the per-distance estimator, the others with the stratified one.

Probe counts agreed with uniquely aligned reads (STAR^50^; Pearson r 0.988 in mouse and 0.944 in worm). In zebrafish r was 0.998 for exactly matching reads and 0.767 for all reads, as reads that differ from the reference are not counted. Homologues of 16 factors were counted as present in a species when two public orthology resources agreed.

### Reading frame, depletion and intron retention

A normal site was coding when it began a coding block of at least 21 nt, other than the first of its transcript. Its competing AGs were in-frame when k was divisible by three and frame-shifting otherwise. A normal site was non-coding when it was an annotated exon start and the next 20 nt overlapped no coding sequence.

The remaining mRNA of each target was measured in the same reads, at its junction probes and at unique exonic 30-mers. A knockdown was called strong when at most 30% remained, moderate up to 50% and weak above that. For C9orf78 in HEK293T cells the 3′ untranslated region was used.

Intron retention after DHX8 loss was measured as unspliced reads across the intron-exon boundary against reads spliced to the normal site. The counts agreed with alignment in two libraries (Spearman 0.969 and 0.944).

### Specificity and independent sets

The second SLU7 set had to exceed its null at 6–12 nt, and this value and the near contrast had to rank first among the 20 relabellings of its six samples. Each other independent knockdown was compared with 21 control comparisons.

Studies of mRNA decay, stress, drugs, infection and senescence were sought in NCBI GEO and recount3 and chosen from their metadata alone (Supplementary Table 1). They cover loss of decay or translation^51–53^, stress^54–58^, drugs^59–61^, viral infection^62^ and senescence^63,64^. A study needed human cells, a matched control, at least two replicates per arm or a time course, and about 20 million reads of at least 50 nt per sample. Three of 17 comparisons (two with arsenite, one with heat shock) had too few reads at 6–12 nt and are not shown.

For ageing, age labels in eight GTEx tissues were permuted within strata of sex, cause of death, RNA integrity and ischaemic time.

### Structural measurements

Coordinates of human and yeast C*, P and intron-lariat spliceosomes came from the Protein Data Bank. Exon positions are numbered from +1, the first nucleotide after the normal AG, so a competing AG at distance k has its G at +k. Distances are minimum distances between heavy atoms, and at most 5 Å was counted as a contact (4 Å for the NKAP residues that touch PRPF8). The normal AG counted as docked when the last 5′-exon nucleotide was bonded to +1 (P complex) or lay within 6 Å of it (C* complex), and intron position −1 lay within 4 Å of the first intron nucleotide.

Three human entries have the 3′ exon modelled beyond +2 (7W59, 7W5A and 7W5B)^7^. They contain the same substrate model and count as one observation. In their maps the 3′ exon has about one third of the density of the 5′ exon. In 8C6J^8^ an intron without a docked AG takes the path of the 3′ exon. Its nucleotides were counted from U171, which lies on +1 of 7W5B after superposition (1.9 Å between C1′ atoms); nucleotide 11 lies on +12 (1.1 Å). The tail of DHX8 comprises residues 1190–1220 and its core residues 530–1189. The RNA-binding site marked in Fig. 7b comprises the DHX8 residues aligned with Prp22 residues within 4 Å of exon nucleotides +13 to +21 in 6BK8; P1137 is nearest to +12.

Models were superposed on 7W5B by the C-alpha atoms of PRPF8 residues 801–1760. Interface areas are the solvent-accessible area that a partner chain covers (Shrake-Rupley^65^, probe 1.4 Å).

### Position of the range boundaries

The profiles of NKAP, the four 3-nt factors and the H1299 degron were fitted by weighted least squares with windows of sharp or logistic edges, an exponential decay, a power law, a free profile and a flat line. Fits were compared by the Akaike criterion^66^ and by the error in predicting held-out replicates. Edge intervals are profile-likelihood intervals; those from gene resampling come from 200 refits.

A window with logistic edges was better than an exponential by 86 units of the Akaike criterion for NKAP and by 15 units for DHX8 loss in H1299. A common edge for the two was worse by 12 to 26 units. Because AGs at 6–12 nt also rise in U2OS and HCT116 cells, a shoulder at 6–11 nt was added (Supplementary Fig. 2). With it, the DHX8 edge lies at 12.25 nt in H1299 and both U2OS sets and at 12.0 nt in HCT116; without it, the rise to half height lies at 12.2, 12.2, 11.1 and 9.0 nt. The ranges predicted for the held-out set were derived with the shoulder and, for HCT116, with the scramble controls then available, from a second HCT116-derived line; all HCT116 values given here use the controls of the same line.

Branch points came from a published compilation^67^, with lariat read counts from a second study^68^. For each site we took the position with most experimental sources between 8 and 100 nt upstream of the normal AG. Sites were divided into four groups between the 10th and 90th percentiles of this distance, and the DHX8 data of three cell lines were pooled. The boundary was the start of a raised stretch of six positions.

The test statistic was the slope of the boundary on the median distance, expected to be 0 if the normal AG is the origin and −1 if the branch point is. As a positive control, a boundary fixed to the branch point was simulated by shifting each distance k to k − (D − 25), where D is the distance from the branch point to the normal AG and 25 nt its median. The slope was then −0.94 (−1.05 to −0.74). With the nearest instead of the best supported branch point, the slope was −0.12 (−0.12 to −0.01). For NKAP, with fewer reads, the upper end of the plateau lay at 10.5, 12.5, 10.5 and 10.5 nt in a fit to differences of three bases (slope −0.06, −0.54 to 0.69).

### Strength and order of competing AGs

Strength is the MaxEnt score of the 3′ splice site^26^. For Fig. 6c, AGs preceded by C or T were divided into thirds at cut points set from sequence alone (−5.33 and 0.29 at 13–24 nt, −3.92 and −0.61 at 6–12 nt). The share of a third is the number of reads at its competing AGs divided by that at their normal sites. The control ratios at 13–24 nt rest on 27 to 329 reads at weak sites. The fall after DHX8 loss remained in all five sets without the five genes with most reads. Among AGs with at least one control read the ratio also fell in all five, and the interval excludes zero change in four (16 such weak sites in the held-out set; Supplementary Data 4).

Use and retention in unperturbed cells were measured at the expressed sites of the HeLa, U2OS, H1299 and HCT116 controls; retention is here the share of unspliced reads, averaged over sites. Sites with an AG at 6–12 nt were compared with sites without one, matched for splice site score, reading-frame class and expression. The expected number of AGs at a distance is their frequency deeper in the same coding exons, at the same codon phase.

To test whether one competing AG influences another, sites with one at 4–12 nt and one at 13–24 nt, or two at 13–24 nt, were compared with sites that have only one of the two. The single AGs were matched for distance, base before the AG, reading-frame class and baseline use. The gain is the share of reads at an AG after loss minus that in controls.

### Statistics, reproducibility and software

The HeLa, DHX8, tumour and cell-line values and the pooled order test were recomputed from the counts with independently written code.

The measures were defined on the first data sets. The DHX8 boundary, the responsive sites and the ratio of strong to weak AGs were then fixed and evaluated once on the held-out set.

Analyses used Python 3.10.19 with numpy 2.2.6^69^, pandas 2.3.3 and scipy 1.15.2^70^, C programs compiled with gcc 13.3.0, and STAR 2.7.10b.

## Data availability

All sequencing data are public under the accessions listed in Supplementary Data 1. Source data are provided with this paper.

## Code availability

Scripts that calculate the main results from read counts and that draw the figures are provided with their data tables as Supplementary Code. The code is released under the MIT License.

## Acknowledgements

This work was supported by NIH R01 grant 5R01HG014004.

## Author contributions

H.C. conceived and designed the study, developed the framework and software, performed the analyses and wrote the manuscript. S.S. contributed to conceptual development, biological interpretation and manuscript editing.

## Supplementary Information

### Supplementary Figures

**Supplementary Fig. 1.**
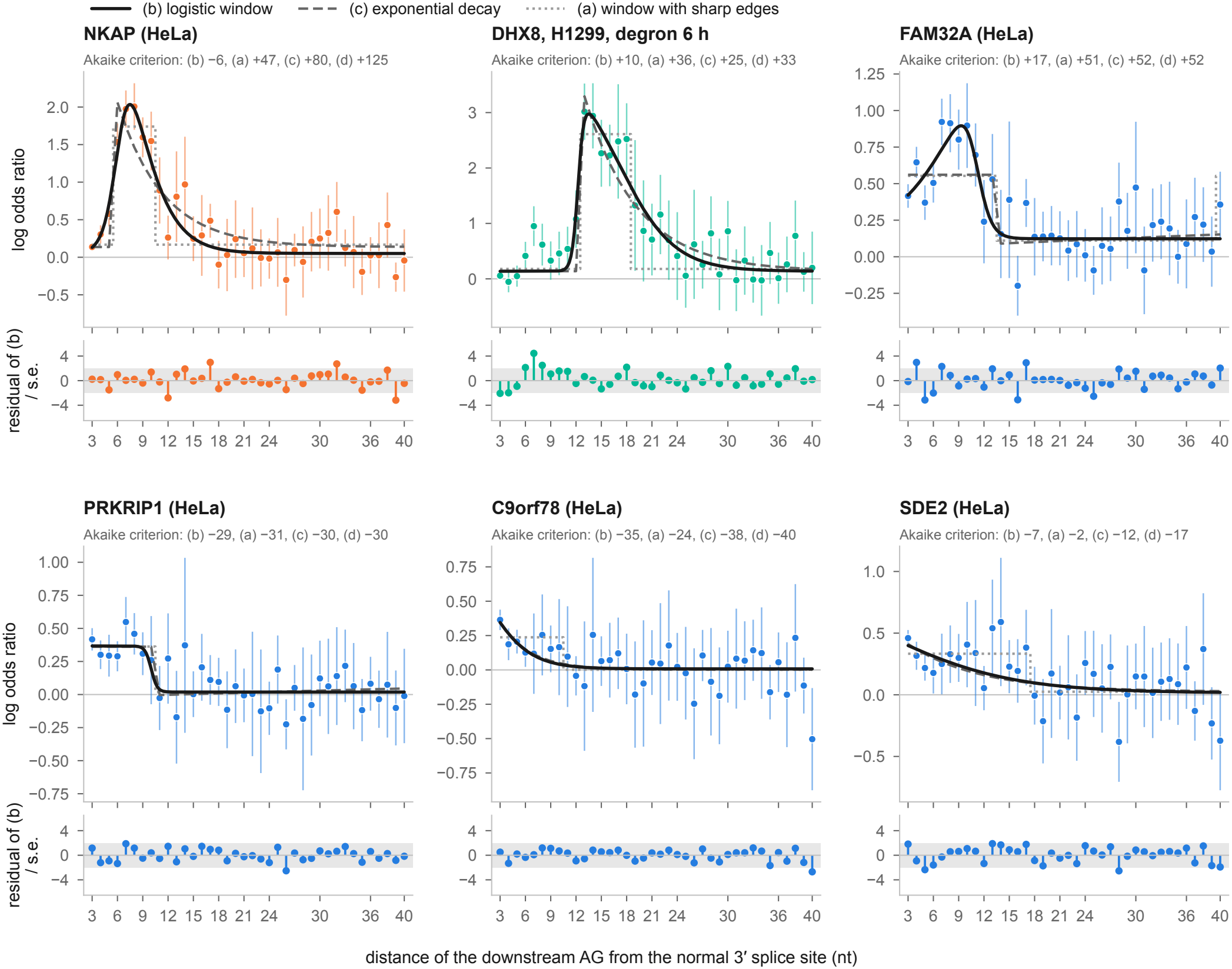
Fitted shapes of the distance profiles of six perturbations. Points and bars, per-distance log odds ratios with 95% intervals (1.96 standard errors from gene resampling) (orange, NKAP; aqua, DHX8 loss in H1299; blue, the four 3-nt factors). Black line, window with logistic edges (b); grey dashed line, exponential decay (c); grey dotted line, window with sharp edges (a). Numbers above each panel, Akaike criterion of each shape minus that of the free profile; for (b), the better of fits with one or two edge widths is given and the fit with two is drawn; (d), power law, not drawn. Below, residuals of the logistic window in standard errors; grey band, ±2.

**Supplementary Fig. 2.**
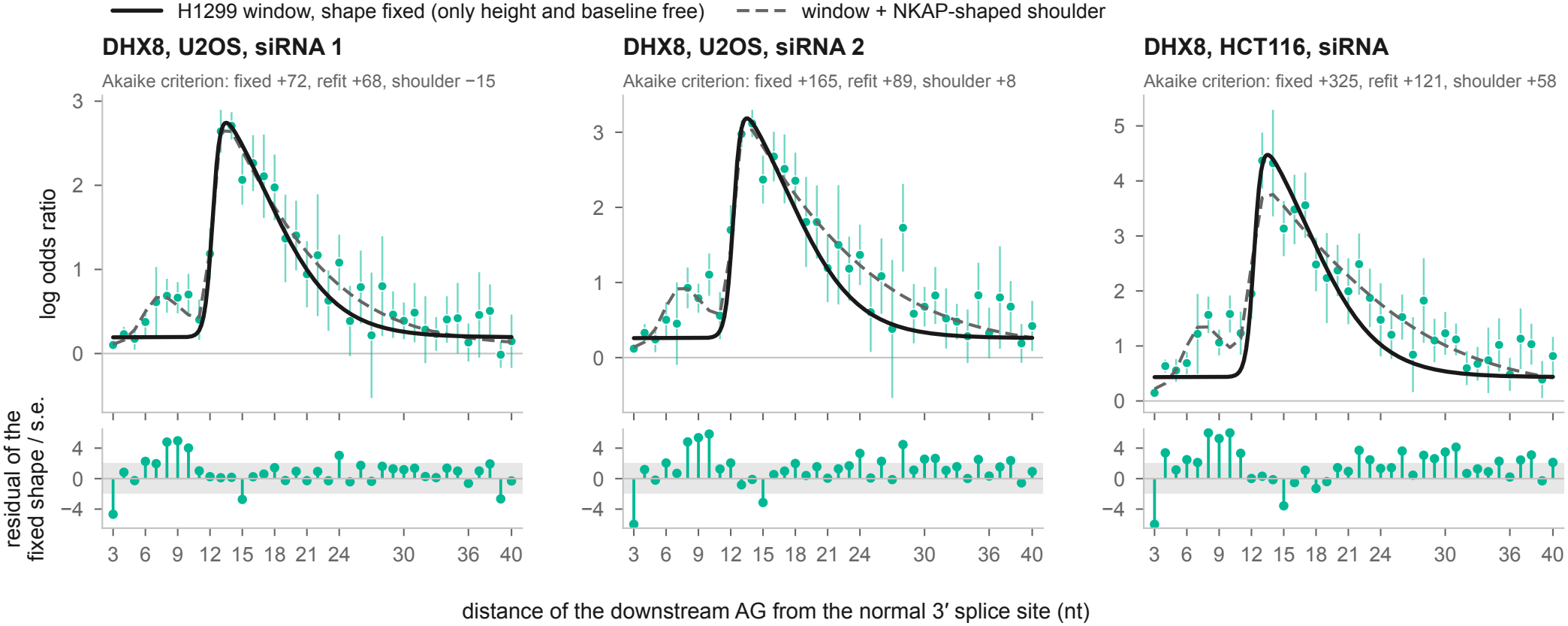
Transfer of the H1299 window to the other DHX8 sets. Points and bars, per-distance log odds ratios with 95% intervals (1.96 standard errors from gene resampling). Black line, the window fitted to H1299, with only its height and baseline free; grey dashed line, a window fitted anew together with an NKAP-shaped shoulder at 6–11 nt. Numbers above each panel, Akaike criterion minus that of the free profile for the fixed window, for a window fitted anew and for the window with a shoulder. Below, residuals of the fixed window in standard errors; grey band, ±2. Four residuals beyond ±6 are drawn at the limit (values in Source Data).

**Supplementary Fig. 3.**
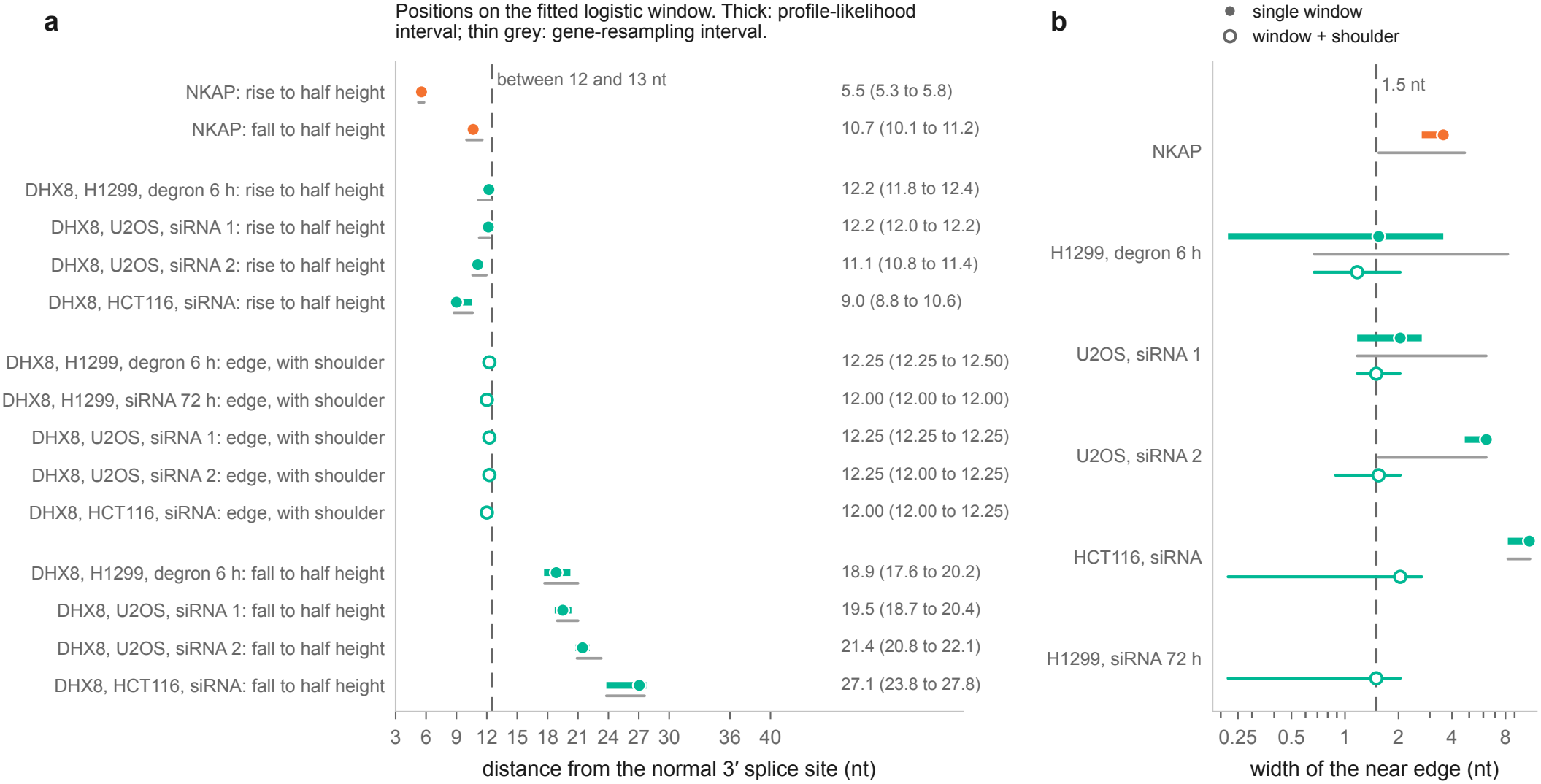
Positions and widths of the edges of the fitted windows. Orange, NKAP knockdown; aqua, DHX8 loss. **a**, Distances at which the logistic window rises to half height and falls to half height. Filled points, single window; thick coloured bars, profile-likelihood intervals; thin grey bars, intervals from 200 gene resamples. Open points, midpoint of the near edge of the window with a shoulder at 6–11 nt (grid of 0.25 nt). Numbers, estimate and profile-likelihood interval; dashed line, between 12 and 13 nt. The held-out set (H1299, siRNA at 72 h) is shown with the shoulder only, the form in which it was predicted. **b**, Width of the near edge (10% to 90%). Filled points, single window; open points with thin bars, window with a shoulder; dashed line, 1.5 nt.

### Supplementary Tables

**Supplementary Table 1.** Data sets. The runs of every perturbation set and the sources of the tumour, cell-line and tissue data are listed in Supplementary Data 1. The 40 perturbations in cultured cells are 17 HeLa knockdowns, five DHX8 sets, eleven ENCODE knockdowns and seven knockdowns from other laboratories (SLU7, C9orf78, FAM32A, SDE2 with two siRNAs and CDC40 with two shRNAs).

| **Group** | **Cells or tissue** | **Perturbation** | **Accession** | **Reads counted** |
|---|---|---|---|---|
| HeLa siRNA series | HeLa | 17 knockdowns, five batches of control siRNA | GEO GSE198614 | both mates, all reads |
| DHX8 sets | H1299, U2OS, HCT116 | degron at 6 h and siRNA at 72 h (H1299), two siRNAs (U2OS), siRNA (HCT116) | GEO GSE294344 | mate 1 |
| SLU7, second laboratory | PLC/PRF/5 | siRNA | GEO GSE246237 | mate 1 |
| Knockdowns from other laboratories | HEK293T, HeLa, H460 | knockdown of C9orf78, FAM32A, SDE2 or CDC40 | GEO GSE176517, GSE298809, GSE143258; BioProject PRJNA1097204 | mate 1 |
| ENCODE knockdowns | K562, HepG2 | CRISPR or shRNA against nine proteins | ENCODE (Supplementary Table 5; Supplementary Data 1) | mate 1; both mates for EFTUD2 |
| Decay references | HeLa, HEK293 | knockdown of UPF1, SMG6, SMG7, or SMG6 with SMG7 | GEO GSE86148, GSE109143 | junction counts from recount3 |
| Translation inhibitor | HEK293T | emetine | GEO GSE89774 | junction counts from recount3 |
| Stress | HeLa, HaCaT, HEK293, HCT116 | UV-C, heat shock, arsenite, H2O2 | GEO GSE95227, GSE85510, GSE247417, GSE79680, GSE70803, GSE75962 | junction counts from recount3; reads for GSE247417 |
| Drugs | HeLa, HCT116 | CLK inhibitors, E7107, doxorubicin | GEO GSE81485, GSE96917, GSE77841 | junction counts from recount3 |
| Virus infection | fibroblasts, A549 | HSV-1, influenza A | GEO GSE103763, GSE121155 | junction counts from recount3 |
| Replicative senescence | fibroblasts | senescent against proliferating or early-passage cells | GEO GSE109700, GSE60340 | junction counts from recount3 |
| Tumours | TCGA, 33 projects | groups defined from somatic variants or methylation | recount3; public MC3 calls | junction counts from recount3 |
| Cancer cell lines | CCLE | groups defined from FAM50A or FAM50B expression | SRA SRP186687; DepMap 24Q4 | junction counts from recount3 |
| Normal tissues | GTEx v8, eight tissues | donor age group | recount3 | junction counts from recount3 |
| *Fam50a* knockout, zebrafish | embryo heads | germline knockout, 5 and 5 pools | GEO GSE145711 | all reads |
| *Fam50a* knockout, mouse | testis | knockout in germ cells, 3 and 3 | GEO GSE236388 | both mates, all reads |
| *Fam50a* knockout, mouse | white adipose tissue | knockout in adipocytes, 3 and 3 | GEO GSE267815 | both mates, all reads |
| *C. elegans* mutant | whole L3 larvae | weak allele of *mog-5*, 3 and 3 libraries | GEO GSE245899 | mate 1 |
| *Arabidopsis* XCT mutants | *Arabidopsis thaliana* | *xct-2*, *xct-1*, and *xct-2* carrying fission yeast *xap5*; 12 libraries | GEO GSE67813 | all reads |

**Supplementary Table 2.** Gains upstream and downstream of the normal AG after loss of DHX8 or SLU7. Each cell gives the mean of the per-distance log odds ratios upstream of the normal AG, followed by the mean downstream. Means over single distances differ slightly from the zone values quoted in the text. Read numbers, differences and the other data sets are in Supplementary Data 2.

| **Distance from the normal AG (nt)** | **DHX8 degradation, H1299** | **DHX8 siRNA 72 h, H1299** | **DHX8 siRNA 1, U2OS** | **DHX8 siRNA 2, U2OS** | **DHX8 siRNA, HCT116** | **SLU7 knockdown, HeLa** |
|---|---|---|---|---|---|---|
| 3 | 0.00; 0.06 | 0.01; 0.15 | −0.02; 0.10 | 0.07; 0.12 | 0.07; 0.15 | 0.02; 0.27 |
| 4–5 | −0.15; 0.00 | 0.50; 0.84 | 0.09; 0.20 | 0.36; 0.29 | 0.52; 0.59 | 0.40; 1.14 |
| 6–12 | 1.13; 0.63 | 1.75; 1.78 | 0.47; 0.66 | 1.05; 0.86 | 1.41; 1.33 | 1.42; 2.81 |
| 13–20 | 0.81; 2.21 | 1.85; 4.15 | 0.61; 2.07 | 1.59; 2.45 | 1.80; 3.24 | 1.26; 1.47 |
| 21–30 | 1.02; 0.57 | 2.48; 1.76 | 0.99; 0.69 | 2.04; 1.03 | 2.07; 1.56 | 0.92; 0.95 |
| 31–40 | 0.90; 0.21 | 2.34; 1.04 | 0.94; 0.31 | 1.96; 0.54 | 1.94; 0.80 | 0.70; 0.71 |

**Supplementary Table 3.**
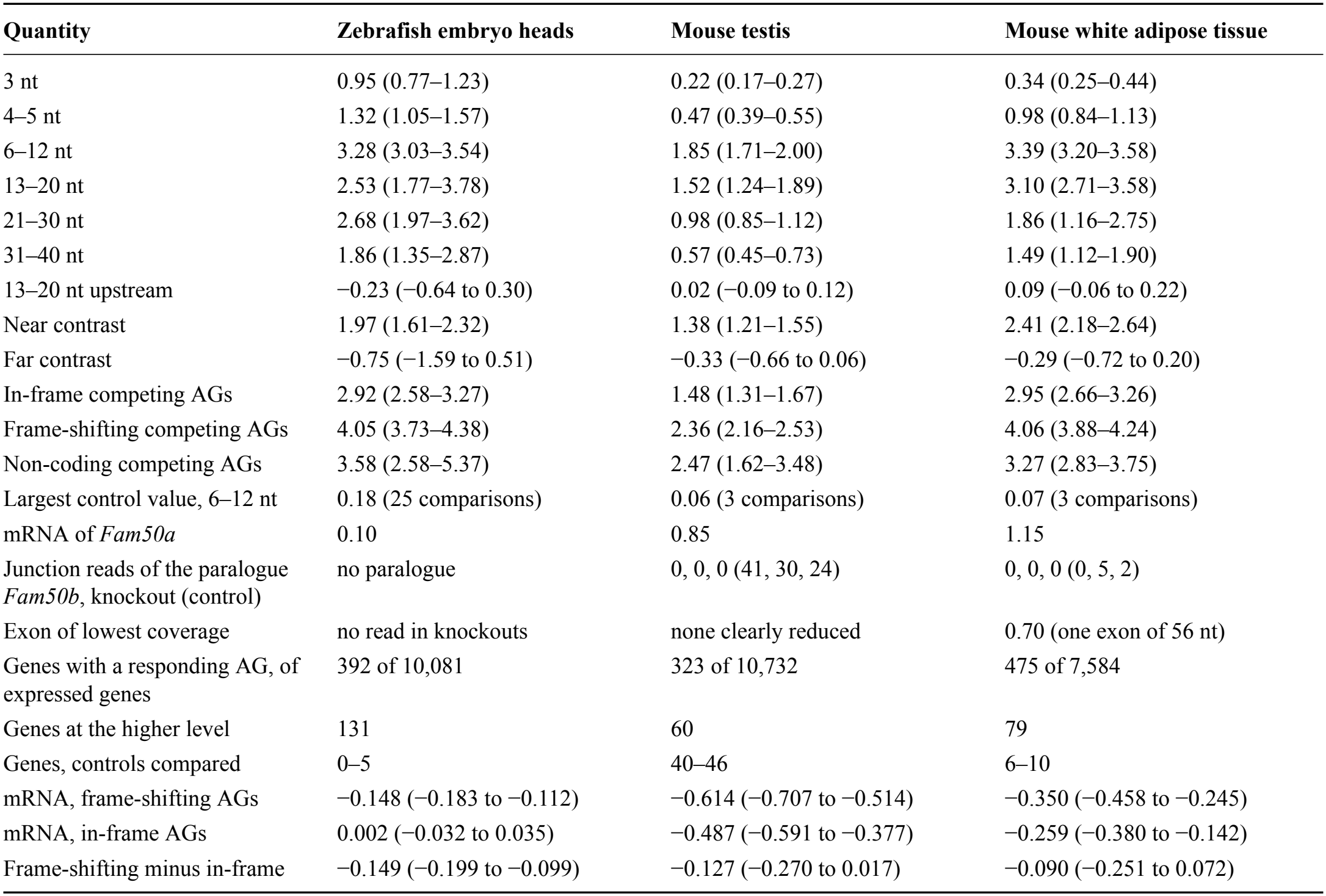
Knockouts of *Fam50a* in zebrafish and mouse. Values are log odds raLoss of the helicase DHX8 opens a third, more distant range (Fig. 3a). In H1299 cells six hours after DHX8 was degraded through an inducible tag (degron), use of AGs at 3 nt and at 4–5 nt is unchanged. AGs at 6–12 nt (the near range) are activated (0.63),os, knockout against control (five libraries per arm in zebrafish, three in each mouse set), with 95% intervals from gene resampling. Rows by frame class are at 6–12 nt. The mRNA of *Fam50a* is given as the ratio of its reads, knockout over control; both mouse sets are whole tissue, in which one cell type carries the knockout, so the ratio changes little. A gene has a responding AG when the competing AGs 3–40 nt downstream of a site together receive at least 10% of its reads after loss and less than 2% in controls, or at least 25% and less than 5% (the higher level), with a share above that of the controls in every knockout library. Chromosome 23 of the zebrafish, which carries *fam50a*, is left out of the counts. The last three rows give the log2 mRNA ratio of the responding genes, knockout over control, minus that of genes matched for expression, with 95% intervals from 10,000 draws of matched genes. Further values are in Supplementary Data 2 and 3.

**Supplementary Table 4.** Loss of XCT, the homologue of FAM50A and FAM50B, in *Arabidopsis* (GSE67813). Values are stratified log odds ratios against the wild type for AGs preceded by C or T, with 95% intervals from gene resampling; three libraries per genotype. The control column gives the largest absolute value among six comparisons of wild-type libraries with one another. At 3 nt only two competing AGs were usable and no interval was computed. Upstream zones had 4 to 27 reads per arm. One junction carries 30% of the reads of *xct-2* at 13–20 nt. The published loss-of-function allele *xct-2*^25^ retains 58% of the XCT reads. All zones and the comparison of *xct-2* with the line carrying fission yeast *xap5* are in Supplementary Data 2.

| **Quantity** | ***xct-2*** | ***xct-1*** | ***xct-2* with fission yeast *xap5*** | **Largest control comparison** |
|---|---|---|---|---|
| 3 nt | −0.17 (no interval) | −0.09 (no interval) | 0.35 (no interval) | 0.66 |
| 4–5 nt | −0.22 (−0.55 to 0.65) | −0.12 (−0.47 to 0.78) | 0.18 (−0.10 to 0.74) | 0.18 |
| 6–12 nt | 1.02 (0.65–1.32) | 0.51 (0.12–0.78) | 0.68 (0.36–0.89) | 0.09 |
| 13–20 nt | 1.97 (1.05–2.88) | 1.32 (0.74–1.97) | 1.26 (0.49–2.07) | 0.89 |
| 21–30 nt | 3.02 (2.21–3.72) | 2.07 (1.24–2.75) | 2.26 (1.49–2.92) | 2.05 |
| 31–40 nt | 1.85 (1.22–2.82) | 1.52 (0.92–2.36) | 0.92 (0.23–1.85) | 1.66 |
| 13–20 nt upstream | 0.38 (−0.85 to 1.39) | −0.18 (−0.78 to 1.28) | 0.45 (−0.16 to 2.08) | 0.64 |
| Near contrast | 1.24 (0.17–1.74) | 0.63 (−0.45 to 1.07) | 0.50 (−0.20 to 0.83) | 0.27 |
| Far contrast | 0.95 (−0.02 to 1.96) | 0.81 (0.15–1.58) | 0.58 (−0.20 to 1.46) | 0.83 |

**Supplementary Table 5.** The eleven ENCODE knockdown sets. Remaining target RNA is the knockdown as a percentage of the control, pooled over the two replicates, with the two replicates in parentheses. It was measured with unique exonic 30-mers, which define the strength, and with the junction probes of the gene. Strength: strong, at most 30% remaining; moderate, up to 50%; weak, above 50%. Contrasts are on the per-distance estimator of Fig. 5a, with 95% intervals from gene resampling.

| **Target** | **Cell line** | **Method** | **Remaining RNA, exonic 30-mers** | **Remaining RNA, junction probes** | **Strength** | **Near contrast (95% interval)** | **Far contrast (95% interval)** |
|---|---|---|---|---|---|---|---|
| CDC40 | K562 | CRISPR | 32% (34, 30) | 27% (25, 30) | moderate | +0.26 (0.09–0.44) | −0.29 (−0.54 to −0.02) |
| CACTIN | K562 | CRISPR | 96% (93, 99) | 81% (77, 83) | weak | +0.07 (−0.05 to 0.20) | −0.08 (−0.28 to 0.14) |
| EFTUD2 | K562 | shRNA | 22% (21, 23) | 23% (22, 24) | strong | −0.14 (−0.32 to 0.04) | +0.20 (−0.06 to 0.39) |
| SNRNP200 | K562 | shRNA | 49% (54, 45) | 42% (42, 42) | moderate | +0.01 (−0.12 to 0.12) | −0.17 (−0.36 to 0.00) |
| AQR | K562 | shRNA | 38% (39, 38) | 36% (36, 35) | moderate | +0.06 (−0.10 to 0.22) | −0.31 (−0.53 to −0.03) |
| PRPF8 | K562 | CRISPR | 54% (52, 56) | 52% (49, 55) | weak | +0.03 (−0.08 to 0.14) | +0.17 (0.04–0.30) |
| RBM22 | K562 | shRNA | 35% (34, 37) | 35% (33, 36) | moderate | +0.12 (−0.02 to 0.26) | +0.10 (−0.06 to 0.33) |
| SNW1 | K562 | CRISPR | 36% (38, 33) | 39% (42, 35) | moderate | −0.02 (−0.12 to 0.07) | +0.16 (0.00–0.39) |
| CDC5L | K562 | CRISPR | 36% (36, 37) | 38% (37, 38) | moderate | +0.11 (−0.03 to 0.25) | −0.13 (−0.29 to 0.15) |
| CDC40 | HepG2 | CRISPR | 59% (58, 61) | 54% (51, 56) | weak | +0.14 (−0.13 to 0.46) | −0.28 (−0.60 to 0.03) |
| CACTIN | HepG2 | CRISPR | 117% (119, 116) | 92% (90, 94) | weak | +0.13 (0.03–0.23) | +0.13 (−0.01 to 0.30) |

**Supplementary Table 6.**
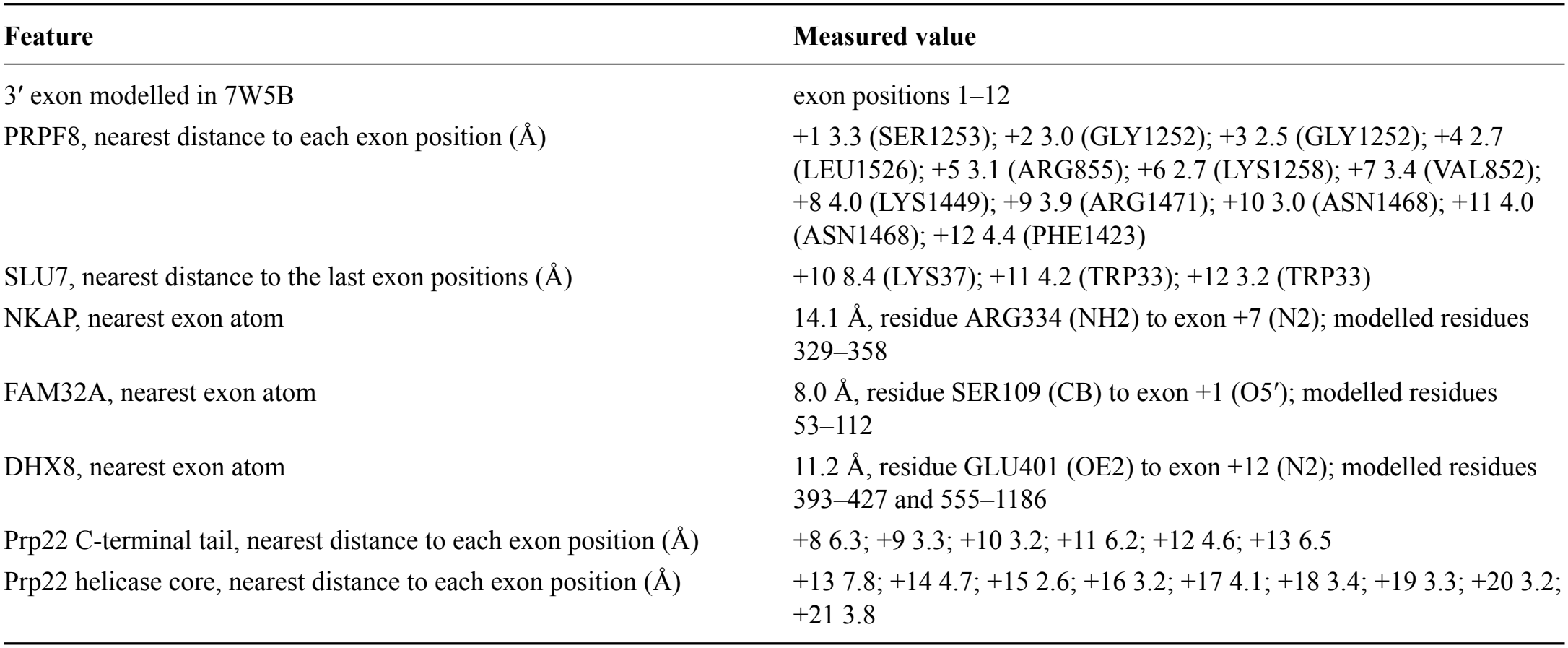
Distances in the human C* complex (PDB 7W5B) and the yeast P complex (PDB 6BK8). Distances are between nearest atoms other than hydrogen. The last two rows are from yeast.

### Supplementary Data and Code

The data tables, the source data of the figures and the code are provided as one archive, Supplementary_Data_and_Code.zip. Supplementary Data 1 to 5 are parts of one workbook in it.

**Supplementary Data 1. Data sets.** Studies and runs with accession, sample, group, cell or tissue, perturbation, replicate, read layout and use, and remaining target mRNA in each HeLa knockdown.

**Supplementary Data 2. Effects by distance.** Frequency and use of competing AGs in four cell lines and retention of introns with and without one; gains upstream and downstream of the normal AG for the HeLa knockdowns, the DHX8 sets and the knockdowns from other laboratories; zone values of the five DHX8 sets and intron retention after loss of DHX8; and mutants of zebrafish, mouse, *C. elegans* and *Arabidopsis*.

**Supplementary Data 3. Genes and sites.** Genes affected in the *Fam50a* knockouts, after NKAP knockdown and in tumours, and competing AGs that respond to loss of a factor, with distance, reading frame and the predicted change of the protein.

**Supplementary Data 4. Strength, order and boundaries.** Use of strong and weak competing AGs before and after loss of each factor, influence of one competing AG on another at the same site, and position of the range boundaries with their dependence on the branch point.

**Supplementary Data 5. Structures and homologues.** Residues modelled, distances to the substrate and interfaces of ten proteins in eight human spliceosome models, homologues of 16 factors in seven species, and conservation of the NKAP residues that contact PRPF8.

**Supplementary Code.** Scripts that calculate the main results from the read counts of every library, with the counts, and scripts and data tables that draw Figs 1 to 8 and Supplementary Figs 1 to 3.

### Supplementary Movie

**Supplementary Movie 1 | Structural and functional map along the 3′ exon coordinate.** Human C* complex (PDB 7W5B) with the first 12 nucleotides of the 3′ exon in the PRPF8 channel, FAM32A near the docked AG, SLU7 at the channel exit, NKAP 14 Å from the exon and DHX8 beyond the modelled RNA. The superposed yeast P complex (PDB 6BK8) shows the exon continuing to +21 into the Prp22 helicase core. The distance profiles and a schematic of the model follow.

